# Arousal-associated astrocytic signaling regulates entorhinal coding and spatial learning

**DOI:** 10.64898/2026.12.01.770617

**Authors:** Kai Zhang, Yan Ma, Minh-Quan Nguyen, Taylor Malone, Yi Gu

## Abstract

Astrocytes actively regulate neural circuits, yet their role in the medial entorhinal cortex (MEC), a key region supporting spatial memory, remains unclear. We show that MEC astrocytic calcium activity is coupled to arousal rather than spatial information or experience, while local excitatory activity shapes its temporal dynamics. Disrupting astrocytic calcium signaling impairs neuronal speed modulation, experience-dependent representation refinement, and spatial learning, implicating arousal-associated astrocytic signaling in regulating MEC circuit function.

## INTRODUCTION

Cognitive function depends on coordinated neuron-astrocyte interactions, with astrocytes regulating neuronal activity, synaptic signaling, and brain homeostasis^1^. Astrocyte dysfunction is increasingly implicated in Alzheimer’s disease (AD) and is potentially involved in disease-associated cognitive impairment^2,3^. This may be particularly relevant to the entorhinal cortex, which is a critical hub for spatial memory and navigation and is among the earliest regions affected by AD pathology^4^. Although accumulating evidence points to astrocytic alterations in the entorhinal cortex in AD^5,6^, the contribution of astrocytes to entorhinal circuit function and spatial cognition has received little attention. Defining this contribution may reveal important circuit mechanisms linking early entorhinal dysfunction to cognitive decline in AD.

Across cortical and cerebellar regions, astrocytic calcium activity is robustly recruited during arousal-associated brain states, including sleep-to-wake transitions^7,8^, locomotion^9,10^, and salient sensory stimuli^9,11^. In the hippocampus, another key region for spatial cognition^12^, astrocytic calcium dynamics also encode spatial and task-relevant information during navigation^13,14^ and exhibit memory-associated representations^15^. Notably, the MEC interfaces with the neocortex and hippocampus, integrating multimodal information required for spatial navigation and memory^16^. Whether MEC astrocyte activity primarily reflects brain state, as reported in many cortical areas, or also encodes spatial and task-related information, as observed in the hippocampus, remains unknown, as does its influence on neuronal representations. This question is particularly important given the rich spatial and self-motion representations encoded by MEC neurons, including grid cells that represent position and other cells encoding speed, head direction, environmental boundaries, and landmarks^17^. We therefore investigated whether MEC astrocytes encode arousal, spatial, or other task-related variables, and how their activity interacts with neuronal representations during spatial learning.

## RESULTS

### MEC astrocytes exhibit distinct temporal and spatial activity patterns from excitatory neurons

We examined the relationship between astrocytic and excitatory neuronal activity in the MEC using simultaneous dual-color two-photon calcium imaging in head-fixed mice navigating virtual reality (VR) linear tracks (Fig. 1a-c). Layer 2 excitatory neurons expressed jRGECO1a in Thy1-jRGECO1a mice^18^ (Fig. 1c), labeling both reelin⁺ stellate neurons and calbindin⁺ pyramidal neurons (Extended Data Fig. 1a-d). Astrocytes virally expressed GCaMP6f under the astrocyte-specific GfaABC1D promoter (Fig. 1a, c, and Extended Data Fig. 1e-g). Water-restricted mice learned to navigate a familiar 10-meter VR track (FT) for a fixed water reward before being introduced to a novel track (NT) containing different visual landmarks and a relocated reward (Fig. 1d). Mice exhibited high reward-predictive licking in the FT and progressively acquired it over seven days in the NT, consistent with learning the new reward location (Fig. 1e, f). Imaging spanned from the final FT session through day 7 of NT learning (Fig. 1d).

**Fig. 1.**
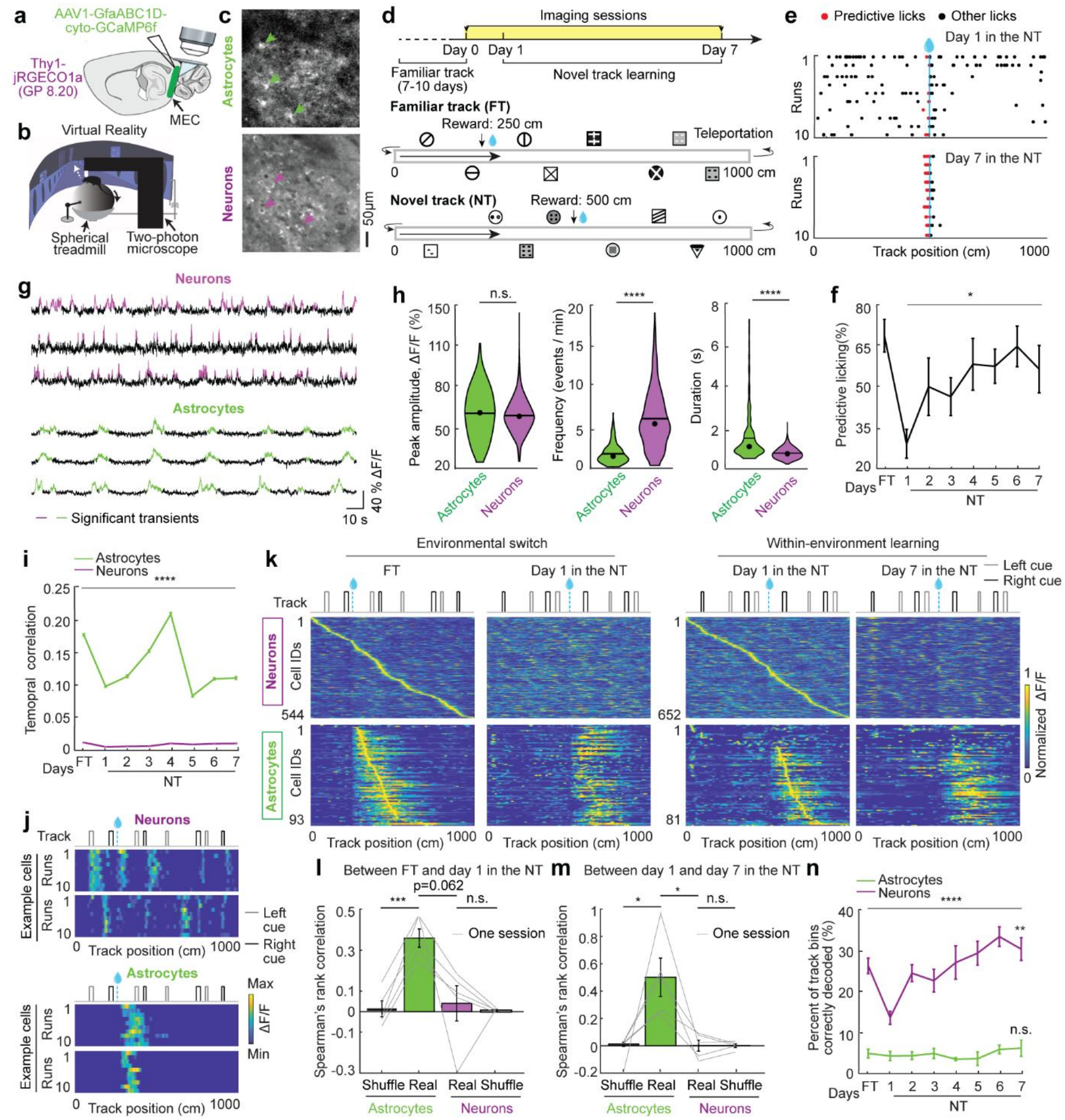
MEC astrocytes exhibit distinct temporal and spatial activity patterns from those of excitatory neurons. **a**, Schematic of virus injection and prism implantation in mouse MEC. **b,** Schematic of two-photon imaging in VR. **c,** Example FOVs from *in vivo* calcium imaging of astrocytes (top) and neurons (bottom). **d,** Task schematic showing the training and imaging schedule. **e,** Example licking behavior of one mouse on day 1 (top) and day 7 (bottom) in the NT. **f,** Predictive licking in the FT and NT (*n* = 5 mice, “*” indicates significant, Pearson correlation between predictive licking and days of learning in the NT, *P* = 0.0259). **g,** Examples of significant calcium transients from neurons (magenta) and astrocytes (green). **h,** Comparison of significant calcium transients between astrocytes (*n* = 314 cells) and neurons (*n* = 982 cells) in the FT from 5 mice. *P* = 0.116 for amplitude, *P* = 3.9 × 10^−100^ for frequency (number of events per minute) and *P* = 3.4 × 10^−46^ for duration (in second), Wilcoxon rank-sum test. **i,** Pairwise correlations of temporal activity among astrocytes and neurons across days (astrocytes: *n* = 5240-13087 cell pairs per day; neurons: *n* = 8229-139195 cell pairs per day; Two-way repeated-measures ANOVA comparing astrocytic and neuronal pairwise correlations across days: *P* = 0). **j,** Run-by-run activity of two example neurons (top) and two example astrocytes (bottom). **k,** Normalized mean ΔF/F of the same neurons (top) and astrocytes (bottom) from 5 mice, sorted by their peak activity locations in the FT during environmental switch (left) and on day 1 in the NT during within-environment learning (right). Each row represents one cell, with its activity normalized between 0 and 1. **l,** Cells were sorted by their peak activity locations on day 1 in the NT. The similarity between the sequences of the same cells in the FT and on day 1 in the NT was quantified using Spearman’s rank correlation, with higher correlations indicating greater similarity (*n* = 5 mice, *P* = 0.000535 for real versus shuffled astrocytic sequences, Paired Student’s *t*-test; *P* = 0.062 for real astrocytic versus real neuronal sequences, and *P* = 0.659 for real versus shuffled neuronal sequences, Wilcoxon signed rank test). Gray line: one session. **m,** Same as in **l**, but comparing day 1 and day 7 in the NT (*n* = 5 mice, *P* = 0.023 for real versus shuffled astrocytic sequences, *P* = 0.026 for real astrocytic versus real neural sequences, *P* = 0.958 for real versus shuffled neural sequences, Paired student’s t-test). **n,** Percentage of correctly decoded track locations (*n* = 5 mice, Pearson correlation between decoding performance and days of learning in the NT: *P* = 0.154 for astrocytes and *P* = 0.0074 for neurons; Two-way repeated-measures ANOVA comparing astrocytic and neuronal decoding performance across days: *P* = 6.9 × 10^−6^). \**P* ≤ 0.05, \*\**P* ≤ 0.01, \*\*\**P* ≤ 0.001, \*\*\*\**P* ≤ 0.0001, n.s., not significant. Error bar represents mean ± s.e.m. Statistical test results are listed in Extended Data Table 1.

During FT navigation, both astrocytes and neurons exhibited robust calcium activity (Fig. 1g). Astrocytic transients had amplitudes comparable to those of neuronal transients but occurred less frequently and lasted longer (Fig. 1h). Since GCaMP6f exhibits a similar rise time and a shorter decay time than jRGECO1a *in vivo*^19^, the longer astrocytic transients likely reflect intrinsic differences in calcium dynamics rather than indicator kinetics.

Whereas neuronal activity was temporally heterogeneous (Fig. 1g), astrocytic activity was highly synchronized across the field of view (FOV) (Fig. 1g). Accordingly, pairwise correlations between astrocytic regions of interest (ROIs) were substantially higher than those between neuronal ROIs (Fig. 1i) and remained high across anatomical distances (Extended Data Fig. 2), indicating distinct temporal organization of astrocytic and neuronal population activity.

We next compared the spatial activity patterns of astrocytes and neurons. In the FT, individual excitatory neurons displayed stable spatial activity across runs (Fig. 1j, top), with the population activity spanning the track (Fig. 1k, top left). Upon exposure to the NT, neuronal representations remapped (Fig. 1k, top left) and progressively evolved during learning (Fig. 1k, top right), consistent with context- and experience-dependent spatial representations. In contrast, individual astrocytes exhibited spatially consistent activity concentrated in the post-reward region (Fig. 1j, bottom), producing highly synchronized activity across the population (Fig. 1k, bottom left). In the NT, astrocytic activity shifted to the region after the new reward location, with little progressive refinement with experience (Fig. 1k, bottom). These results suggest that astrocytic calcium activity is closely associated with post-reward location but is less modulated by environmental context or experience than neuronal activity.

To further assess context- or experience-dependent changes in astrocyte activation sequences, we sorted astrocytes by their peak activation locations on NT day 1 and compared their order with that in the preceding FT session (Fig. 1l) and NT day 7 (Fig. 1m). In both comparisons, astrocytic sequences were preserved above chance and more stable than simultaneously recorded neuronal sequences (Fig. 1l, m). These findings suggest that astrocytic activity sequences are less sensitive to environmental context and experience than neuronal sequences. Astrocytic activity supported substantially less accurate position decoding than neuronal activity, which remained constant during learning, whereas neuronal position decoding progressively improved (Fig. 1n).

Together, these results reveal distinct temporal and spatial dynamics in MEC astrocytes and excitatory neurons. Astrocytic calcium activity remains highly synchronized and concentrated after reward-related events across environments and learning stages, suggesting mechanisms distinct from those shaping context- and experience-dependent neuronal spatial coding.

### Astrocytic calcium activity is associated with arousal

Hippocampal astrocytes have been shown to exhibit pre-reward activity that develops with experience^14^ and to encode spatial locations^13^. In contrast, MEC astrocytes showed post-reward activity with limited experience-dependent refinement (Fig. 1j-n). To further test whether MEC astrocytes also encode spatial information independently of reward, we relocated the reward on the FT (Fig. 2a, rows 1 and 2, left and middle) and delivered rewards at random track locations (Fig. 2a, rows 1 and 2, right). In all conditions, astrocytic calcium activity remained confined to the post-reward region, arguing against encoding of a fixed spatial location or previously learned reward location.

**Fig. 2.**
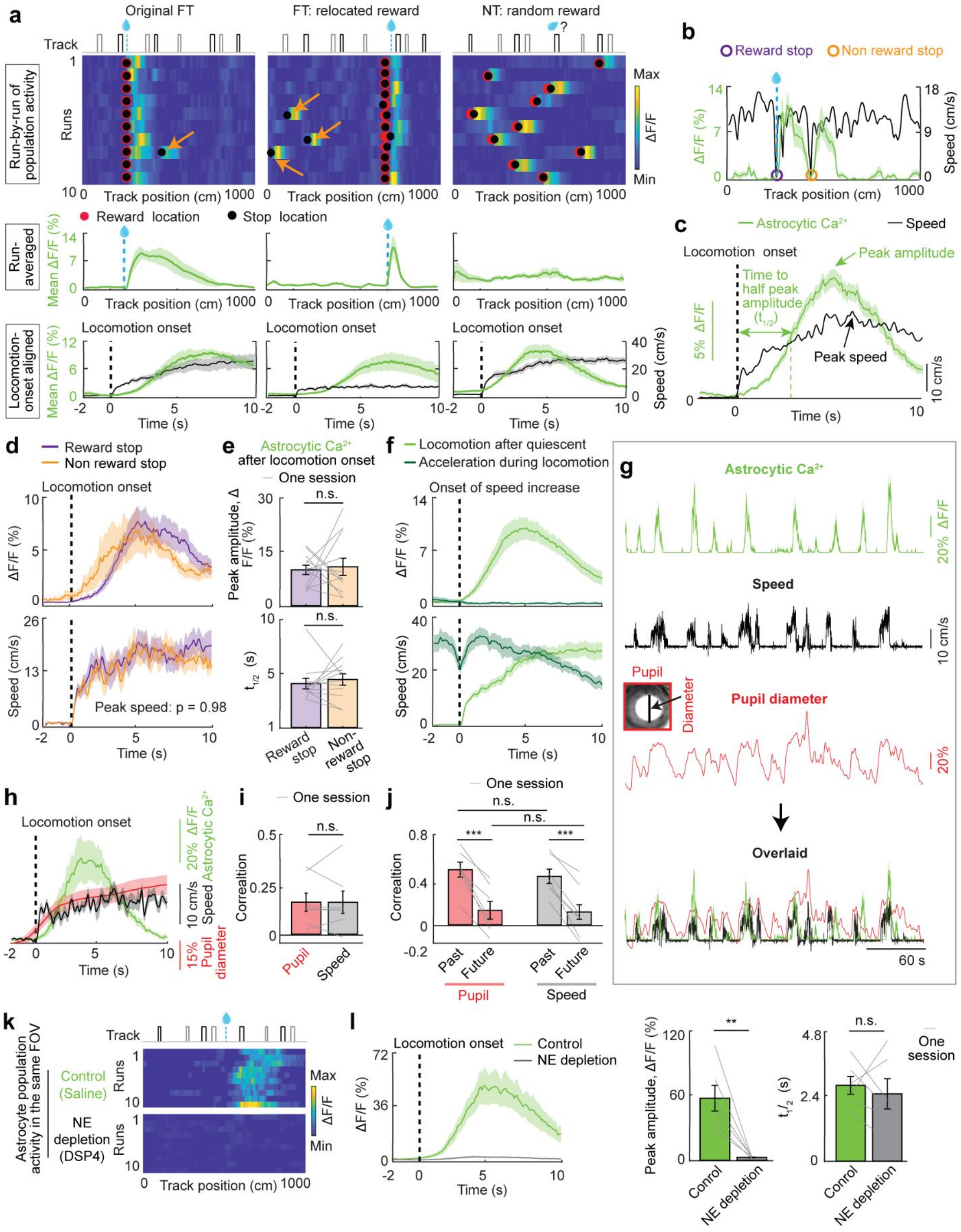
Astrocytic activity is associated with arousal. **a**, Row 1: schematics of track cue templates (top) and run-by-run astrocyte population activity from an example session (bottom). Row 2: astrocyte population activity along the track. Row 3: astrocyte population activity (green, all locomotion events in each session were averaged, and the mean of the average events were combined across sessions) and speed (black) aligned to initial locomotion onset. For rows 2 and 3: original familiar track (FT) (left), *n* = 5 sessions from 5 mice; relocated reward in the FT (middle), *n* = 4 sessions from 2 mice; random reward locations in the novel track (NT) (right), *n* = 8 sessions from 3 mice. **b,** Example session of astrocyte population activity following both reward-associated and non-reward stops (green, *n* = 67 astrocytes) and speed (black) along the track. **c,** Schematic illustrating the peak amplitude and time to half-peak amplitude (t₁/₂) of astrocyte population activity (*n* = 80 astrocytes) and peak speed after locomotion onset. **d,** Astrocyte population activity (top) and speed (bottom) aligned to locomotion onset following reward-associated and non-reward stops. **e,** Peak amplitude and t₁/₂ of locomotion-onset-associated astrocyte population activity following reward-associated and non-reward stops (*n* = 12 sessions containing both types of stops, *P* = 0.793 for peak amplitude and *P* = 0.591 for t₁/₂, Paired student’s t-test). Gray line: one session. **f,** Astrocyte population activity (top) and speed (bottom) aligned to speed increase after quiescence and acceleration during ongoing locomotion (*n* = 10 sessions from 7 mice). **g,** Representative traces of astrocyte population activity (green, *n* = 25 astrocytes), speed (black) and pupil diameter (red), shown individually and overlaid. An example camera image of pupil is shown next to the pupil diameter trace, and the black line indicates the measured pupil diameter. **h,** Astrocyte population activity, speed and pupil diameter aligned to locomotion onset (*n* = 7 sessions from 2 mice). **i,** Correlation between instantaneous pupil diameter or speed and astrocyte population activity (*n* = 7 sessions from 2 mice, *P* = 0.987, Paired student’s t-test). Gray line: one session. **j,** Performances of past and future pupil diameter and speed to predict astrocytic activity (*n* = 7 sessions from 2 mice, *P* = 0.000219 for comparison between past and future pupil diameter, *P* = 0.000242 for comparison between past and future speed; *P* = 0.377 for comparison of between past pupil and speed, *P* = 0.702 for comparison of between future pupil and speed, Paired student’s t-test). Gray line: one session. **k,** Example sessions showing run-by-run astrocyte population activity in the same FOV under control condition (top, saline) and following NE depletion (bottom, DSP4). **l,** locomotion-onset-associated astrocyte population activity (left), and the comparisons of peak amplitude (middle, *P* = 0.00616, gray line: one session) and t_1/2_ (right, *P* = 0.620, gray line: one session) between control and NE-depleted conditions (*n* = 6 sessions from 2 mice, Paired student’s t-test). ** *P* ≤ 0.01, *** *P* ≤ 0.001, n.s., not significant. Shading and error bar represent mean ± s.e.m. Statistical test results are listed in Extended Data Table 1.

Astrocytic calcium events also occurred away from reward sites during transitions from quiescence to locomotion (Fig. 2a, b, orange arrows and circle), suggesting that reward delivery or consumption is not required for astrocytic activation and that locomotion onset could account for post-reward activity. Indeed, astrocytic activity was robustly evoked following locomotion onset, regardless of licking behavior (Extended Data Fig. 3a, b). Furthermore, neither the peak amplitudes nor the time to half-peak of astrocyte population activity (t_1/2_) (Fig. 2c) differed significantly between locomotion onsets following reward-associated stops and stops elsewhere (Fig. 2d, e). Finally, astrocytic activity was not evoked by acceleration during ongoing locomotion (Fig. 2f). These results together link astrocytic calcium activity primarily to locomotion onset following quiescence rather than reward delivery, licking, or ongoing acceleration. We therefore pooled locomotion-onset-associated calcium events across reward and non-reward locations for all subsequent analyses.

Consistent with the above interpretation, astrocytic calcium responses were tightly coupled to locomotion onset across all environmental conditions (Fig. 2a, row 3), with the amplitude and time to half-peak of the responses remaining unchanged during learning (Extended Data Fig. 3c, d), suggesting limited modulation by context and experience.

Because locomotion initiation often accompanies arousal^20^, we asked whether MEC astrocytic calcium activity is associated with arousal, using pupil dilation as a proxy^20^. Simultaneous pupil tracking revealed that locomotion-onset-associated astrocytic activity coincided with pupil dilation (Fig. 2g, h), and models using instantaneous speed or pupil diameter in each imaging session predicted activity equally well, as assessed by the correlation between predicted and observed activity (Fig. 2i). Given the evidence that astrocytes integrate past behavioral events^21^, we additionally incorporated past and future time points of speed or pupil diameter into the models (see Methods). Past behaviors yielded higher correlations than future behaviors, while speed- and pupil-diameter-based models retained comparable performance (Fig. 2j). Thus, astrocytic calcium dynamics are associated with arousal-related state changes, with preceding behavioral signals explaining astrocytic activity better than future signals.

Lastly, we tested dependence on norepinephrine (NE), which primarily mediates arousal-gated astrocytic activity in multiple brain regions^9–11^. DSP4 (N-(2-chloroethyl)-N-ethyl-2-bromobenzylamine hydrochloride)^22^-mediated depletion of forebrain noradrenergic inputs markedly reduced noradrenergic axons in the MEC (Extended Data Fig. 4) and almost completely abolished astrocytic calcium responses, reducing response amplitudes to near zero without altering time to half-peak (Fig. 2k, l). These findings support a critical role for noradrenergic inputs in coupling MEC astrocytic activity to arousal-related state changes.

Together, these findings indicate that MEC astrocytes do not exhibit spatially specific or experience-dependent reward or location representations. Instead, they exhibit a stereotyped, population-wide calcium response associated with arousal and dependent on intact noradrenergic inputs.

### Bidirectional interactions between MEC astrocytes and excitatory neurons

Finally, we investigated MEC neuron-astrocyte interactions, focusing first on how excitatory neuronal activity relates to astrocytic responses. Following locomotion onset, neuronal activity peaked before astrocytic signals (Fig. 3a), suggesting a possible contribution of neuronal activity to the dynamics of astrocytic calcium responses. To further test this possibility, we chemogenetically inhibited MEC layer 2 excitatory neurons using hM4D(Gi) driven by the CaMKIIα promoter and DCZ^23^ while imaging astrocytic calcium activity (Fig. 3b and Extended Data Fig. 5a-f). DCZ administration effectively inhibited neuronal activity (Extended Data Fig. 5g, h) and reduced reward-predictive licking without affecting running speed (Extended Data Fig. 5i-k), consistent with the role of MEC excitatory neurons in spatial memory^24^. Interestingly, neuronal inhibition shortened the time to half-peak of the astrocytic calcium response without significantly affecting peak amplitude (Fig. 3c), despite comparable locomotion behavior following quiescence (Extended Data Fig. 5l). In line with this, neuronal inhibition increased the proportion of astrocytic calcium events occurring during the early phase (≤ 5s) after locomotion onset (Fig. 3d). Together, these findings suggest that excitatory neuronal activity selectively influences the temporal dynamics of astrocytic calcium responses.

**Fig. 3.**
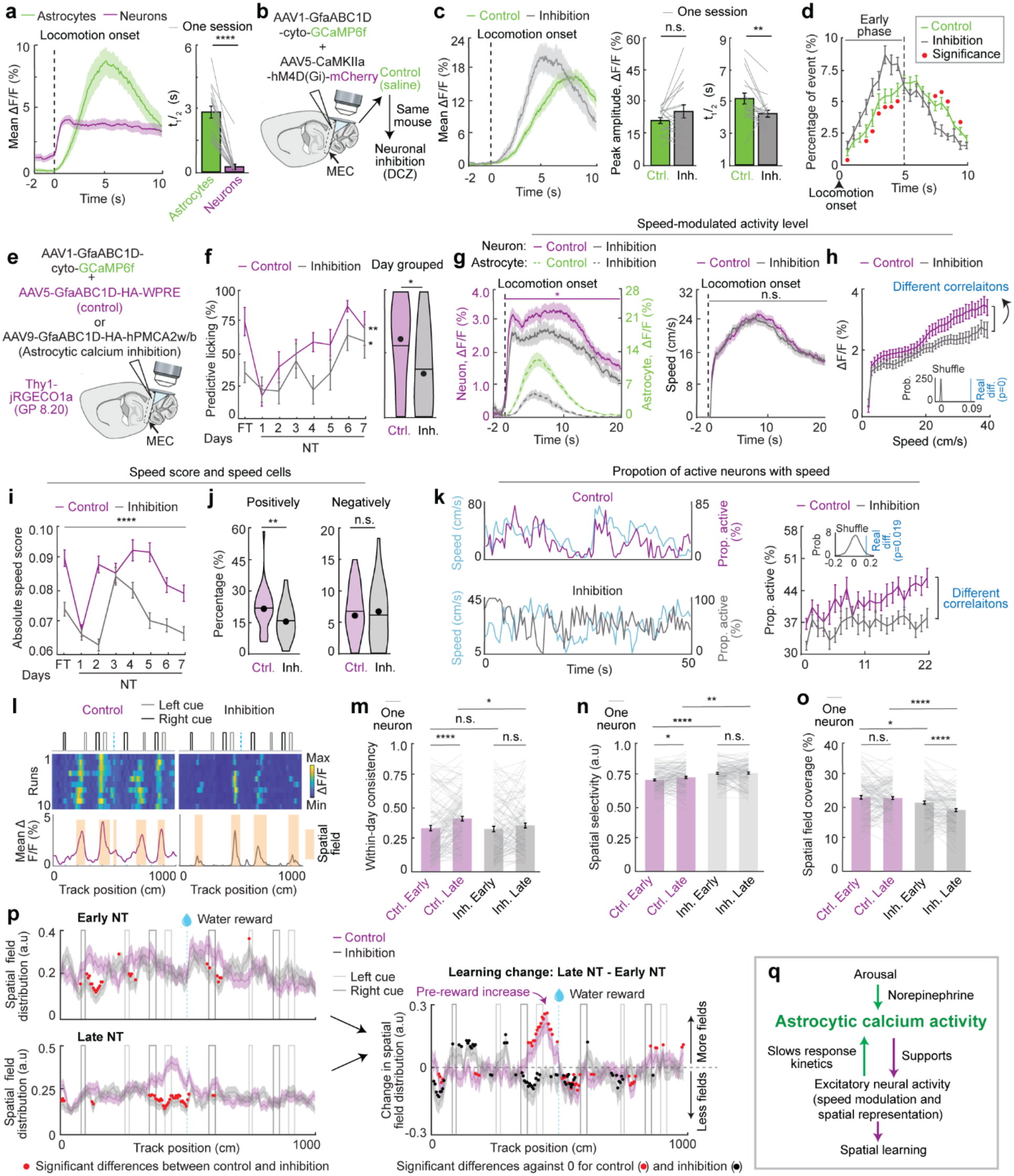
Interactions between astrocytes and excitatory neurons. **a**, Astrocytic and neural population activity following locomotion onset (left) and comparison of t_1/2_ (right, *n* = 17 sessions from 9 mice, *P* = 5.1 × 10^−8^, Paired student’s t-test, gray line: one session). **b,** Schematic of the strategy for inhibiting excitatory neural activity. **c,** Locomotion-onset-associated astrocyte population activity and the comparisons of peak amplitude and t_1/2_ in the control and neural inhibition groups (*n* = 18 sessions from 5 mice, *P* = 0.114 for peak amplitude and *P* = 0.00845 for t_1/2_, Paired student’s t-test, gray line: one session). **d,** Percentage of astrocytic calcium events occurring at different times following locomotion onset in each session (*n* = 18 sessions from 5 mice, significance represents \**P* ≤ 0.05, Paired student’s t-test). **e,** Schematic of the strategy for inhibiting astrocytic calcium activity. **f,** Predictive licking in the FT and NT across days (left, control: *n* = 6 mice, *P* = 0.0054; inhibition: *n* = 7 mice, *P* = 0.031, Pearson correlation across learning days in the NT) and averaged across all days (right, control: *n* = 48 sessions from 6 mice × 8 days; inhibition: *n* = 56 sessions from 7 mice × 8 days, *P* = 0.010, Wilcoxon rank-sum test). **g,** Visualization of astrocytic and neural population activity (left, Two-way repeated-measures ANOVA comparing neural activity between control and inhibition across time, indicated by the magenta line: *P* = 0.031) and speed (right, Two-way repeated-measures ANOVA comparing speed between the control and inhibition groups across time: *P* = 0.925) following locomotion onset. Control: *n* = 28 sessions from 5 mice; inhibition: *n* = 30 sessions from 6 mice. Sessions were selected because they showed closely matched running speeds immediately after locomotion onset and during subsequent sustained locomotion, and combined with detectable astrocytic ROIs. **h,** Neural population activity as a function of running speed, showing the difference in the correlation between neural activity and running speed between the speed-matched control and inhibition groups. Inset, comparison of the observed difference in correlations of the control and inhibition groups (Real diff.) with the null distribution generated from 1,000 permutations of neural activity (Shuffle). *P* indicates the proportion of shuffled differences greater than the observed difference. *P* = 0. Control: *n* = 34 sessions from 5 mice; inhibition: *n* = 36 sessions from 7 mice. **i,** Absolute speed scores of individual neurons across days in speed-matched sessions (control: *n* = 545-908 neurons per day from 5 mice; inhibition: *n* = 552-924 neurons per day from 7 mice, *P* = 1.3 × 10^−21^, Two-way repeated-measures ANOVA). **j,** Percentages of positively (left, *P* = 0.007, Unpaired student’s t-test) and negatively (right, *P* = 0.470, Wilcoxon rank-sum test) modulated speed cells in speed-matched sessions. Control: *n* = 34 sessions from 5 mice; inhibition: *n* = 36 sessions from 7 mice. **k,** Example sessions showing the proportion of active neurons (Prop. active) and running speed in the control and inhibition groups (left) and the correlation between the proportion of active neurons and running speed in the speed-matched control and inhibition groups (right). Inset in right: comparison of the observed correlation difference between the control and inhibition groups (Real diff.) with the null distribution generated from 1,000 permutations of percentage of active neurons (Shuffle). *P* indicates the proportion of shuffled differences greater than the observed difference. *P* = 0.019. Control: *n* = 34 sessions from 5 mice; inhibition: *n* = 36 sessions from 7 mice. **l,** Run-by-run activity (top) and spatial fields (bottom, the blue line indicates the reward location) of an example neuron from the control and inhibition groups. **m,** Within-day consistency of neurons tracked during both early and late learning (control: *n* = 125 neurons from 4 mice; inhibition: *n* = 119 neurons from 4 mice. For comparisons between early and late learning days: control, *P* = 9.6 × 10^−5^ and inhibition, *P* = 0.159, Paired student’s t-test; for comparisons between the control and inhibition groups: early, *P* = 0.949 and late, *P* = 0.027, Wilcoxon rank-sum test, gray line: one neuron). **n,** Spatial selectivity of neurons tracked during both early and late learning (control: *n* = 125 neurons from 4 mice; inhibition: *n* = 119 neurons from 4 mice. For comparisons between early and late learning days: control, *P* = 0.021 and inhibition, *P* = 0.860, Paired student’s t-test; for comparisons between the control and inhibition groups: early, *P* = 3.1 × 10^−7^, Unpaired student’s t-test, and late, *P* = 0.00154, Wilcoxon rank-sum test, gray line: one neuron). **o,** Spatial field coverage of neurons tracked during both early and late learning (control: *n* = 125 neurons from 4 mice; inhibition: *n* = 119 neurons from 4 mice. For comparisons between early and late learning days: control, *P* = 0.655 and inhibition, *P* = 3.3 × 10^−6^, Paired student’s t-test; for comparisons between the control and inhibition groups: early, *P* = 0.031 and late, *P* = 4.1 × 10^−8^, Unpaired student’s t-test, gray line: one neuron). **p,** Spatial field distributions during early (left top) and late (left bottom) learning days in the NT, and learning-dependent changes in these distributions of neurons tracked during both early and late learning (control: *n* = 125 neurons from 4 mice; inhibition: *n* = 119 neurons from 4 mice. Significance represents \**P* ≤ 0.05, Unpaired student’s t-test). **q,** Summary schematic. MEC astrocytes exhibit norepinephrine-dependent calcium signals coupled to arousal, while excitatory neuronal activity selectively shapes their temporal dynamics. Astrocytic calcium signaling contributes to spatial learning by supporting neuronal speed modulation and spatial representations, identifying arousal-associated astrocytic signaling as a key regulator of MEC circuit function during spatial navigation. \**P* ≤ 0.05, \*\**P* ≤ 0.01, \*\*\*\**P* ≤ 0.0001, n.s., not significant. Shading and error bar represent mean ± s.e.m. Statistical test results are listed in Extended Data Table 1.

To investigate the reciprocal influence of astrocytes on neuronal activity, we next examined how suppressing astrocytic calcium signaling affects MEC neural dynamics and spatial learning. Calcium activity in astrocytes and neurons was simultaneously imaged in Thy1-jRGECO1a mice expressing GfaABC1D-HA-hPMCA2w/b^25^ (to enhance astrocytic calcium extrusion; inhibition group) or the control construct GfaABC1D-HA-WPREs (control group) (Fig. 3e). hPMCA2w/b expression was astrocyte-specific (Extended Data Fig. 6a-c) and markedly reduced the amplitudes of locomotion-onset-associated astrocytic calcium responses without altering their time to half-peak (Extended Data Fig. 6d).

Mice underwent FT training followed by NT exposure, as in Fig. 1d. Despite comparable ages and training conditions with the control group (Extended Data Fig. 6e-g), mice in the inhibition group exhibited reduced predictive licking (Fig. 3f) and a trend toward reduced running speeds (Extended Data Fig. 7a). The reduction in predictive licking remained evident as a trend in speed-matched sessions (Extended Data Fig. 7b, c), suggesting impaired reward-location learning beyond locomotion differences.

Given that MEC astrocytic activity accompanied locomotion onset, when arousal and running speed change^20^, we then examined its contribution to neuronal speed modulation using speed-matched sessions from the control and inhibition groups to control for locomotion differences. Astrocytic calcium inhibition reduced neuronal activity following locomotion onset, when the astrocytic calcium activity was robust, as well as during sustained locomotion, when astrocytic calcium activity was minimal (Fig. 3g). Consistently, the inhibition group showed reduced correlations between population neural activity and running speed when both periods were combined (Fig. 3h) or analyzed separately (Extended Data Fig. 7d). These findings raise the possibility that transient astrocytic responses to locomotion onset convey behavioral-state information that supports neuronal speed modulation during subsequent locomotion. Moreover, at the single-neuron level, the inhibition group also exhibited lower absolute speed scores (quantifying the strength of speed modulation for individual neurons^26^, Fig. 3i), lower proportions of positively modulated speed cells^26^ (Fig. 3j), and reduced speed-dependent recruitment of active neurons^27^ (Fig. 3k). By contrast, the percentages of putative grid cells^28^ and cue cells (i.e., neurons preferentially active near virtual landmarks)^29^ did not differ significantly between the two groups (Extended Data Fig. 7e). Together, these results indicate that astrocytic calcium signaling supports speed modulation of MEC neurons.

Lastly, we examined whether astrocytic calcium inhibition altered MEC spatial representations beyond its effects on neuronal speed modulation, given the impaired learning in the inhibition group (Fig. 3f and Extended Data Fig. 7c). To account for group differences in running speed and neuronal speed modulation, we analyzed speed-matched sessions and regressed out instantaneous running speed from neuronal activity using a linear model^30^. We first evaluated neuronal response to novelty on NT day 1. The novelty-induced increase in neural activity^24^ was observed in both groups (Extended Data Fig. 7f). Spatial activity correlations of individual neurons between the last FT day and NT day 1, reflecting initial remapping upon novelty exposure, did not differ between groups (Extended Data Fig. 7g). Thus, astrocytic calcium suppression did not substantially alter the initial neural response to environmental novelty.

We further tracked neurons active during both early (day 1) and late learning (days 6-7) to assess experience-dependent changes in spatial representations. Although temporally averaged neural activity did not differ significantly between groups at either stage (Extended Data Fig. 7h), spatial representations developed differently with learning. Within-day consistency, which is calculated as run-by-run spatial activity correlations (Fig. 3l, top), increased during learning in controls, as reported previously^24^, but not in the inhibition group (Fig. 3m). Although the two groups showed comparable consistency during early learning, the consistency was significantly lower in the inhibition group during late learning (Fig. 3m). We next examined the properties of spatial fields, defined as track regions where neuronal activity exceeded chance (Fig. 3l, bottom). Spatial selectivity, quantified as the difference between in-field and out-of-field activity divided by their sum, improved during learning in controls but not in the inhibition group (Fig. 3n). Overall spatial field coverage (percentage of track bins occupied by spatial fields) remained stable during learning in controls (Fig. 3o), while spatial fields became increasingly concentrated in the pre-reward region during late learning (Fig. 3p), potentially supporting reward prediction^24^. In contrast, the inhibition group exhibited lower field coverage, which further decreased during learning, without a reorganization toward the pre-reward region (Fig. 3o, p). Together, these findings indicate that astrocytic calcium suppression disrupts the experience-dependent refinement of MEC spatial representations, affecting their within-day consistency, spatial selectivity, and field reorganization beyond its effects on neuronal speed modulation.

Collectively, these findings support bidirectional MEC neuron-astrocyte interactions: excitatory neurons shape astrocytic calcium response timing, while astrocytic calcium signaling supports neuronal speed modulation, spatial representations and their refinement with experience, and spatial learning. These findings highlight the importance of neuron-astrocyte interactions in MEC circuit function and spatial cognition. In particular, they raise the possibility that arousal-associated astrocytic calcium signaling links brain state transitions to neuronal representations that support spatial navigation and learning.

## Discussion

The contribution of MEC astrocytes to spatial navigation and memory remains poorly understood. Here, we comprehensively characterize their calcium dynamics, regulation, and interactions with neuronal circuits (Fig. 3q). Astrocytic calcium activity does not directly encode spatial or experience-dependent information but is associated with locomotion onset and pupil dilation and depends on norepinephrine signaling, consistent with arousal-related state transitions. Excitatory neurons shape astrocytic calcium response timing, whereas astrocytic calcium signaling supports neuronal speed modulation, spatial representations and their experience-dependent refinement, and successful spatial learning. Together, these findings suggest that MEC astrocytes contribute to spatial cognition not by directly encoding spatial information or experience, but by supporting neuronal representations through arousal-associated calcium signaling.

A recent study reported increased MEC astrocytic calcium activity during spatial exploration^31^, which encompasses diverse behaviors (e.g., locomotion, sniffing, and rearing), internal states (e.g., novelty and experience), and external features (e.g., environmental landmarks and boundaries), making it unclear which factors drive MEC astrocytic activity. Our findings associate MEC astrocytic calcium activity primarily with arousal rather than environmental features, reward, novelty, or experience. This potentially explains the astrocytic responses during rearing and sniffing, exploratory behaviors that involve arousal-associated body movements^32^. MEC astrocytic activity thus differs from the spatial and task-related activity reported in hippocampal astrocytes^13,14^, while resembling the arousal-associated astrocytic calcium dynamics reported in the cortex and cerebellum^7–11,33–41^, and in other hippocampal studies^21,41^.

Although arousal appears to be the primary driver MEC astrocytic calcium signals, inhibiting excitatory neurons selectively shortened the time to half-peak of astrocytic responses, indicating additional regulation of temporal dynamics. Similarly, synaptic glutamatergic input can modulate astrocytic responses without serving as their primary trigger^42^. Astrocytes may integrate local glutamatergic and GABAergic signals from neurons with broader neuromodulatory inputs^43^. These neuronal inputs may differ in their timing and spatial distribution, such that suppressing excitatory neuronal activity reduces the contribution of local, asynchronous synaptic signals and allows astrocytic responses to reach half-peak earlier following arousal-related modulation. Together, our findings raise the possibility that neuronal interactions and arousal-related signals differentially shape the timing of astrocytic responses.

Our study further showed that suppressing astrocytic calcium signaling reduced locomotion and impaired spatial learning, alongside reduced neuronal speed modulation and impaired experience-dependent refinement of spatial representations. Arousal-associated astrocytic calcium signaling may therefore link brain state transitions to neuronal dynamics during navigation^10^. These effects could involve astrocytic contributions to sensory integration^44^, locomotion responses^9,10^, neuronal excitability, network oscillations, and synaptic plasticity^45^. Further studies are needed to disentangle these contributions and identify the underlying circuit and molecular mechanisms.

Collectively, our findings identify MEC astrocytes as a potential link between arousal and spatial cognition, supporting neuronal computations through state-associated calcium signaling rather than direct spatial encoding. Given the early vulnerability of the MEC in AD, the prominent spatial memory deficits associated with the disease^4^, and astrocytic alterations in the entorhinal cortex in AD^5,6^, our findings raise the possibility that disrupted astrocyte-mediated regulation of entorhinal neural circuits contributes to disease-related cognitive dysfunction.

## RESOURCE AVAILABILITY

### Lead contact

Requests for further information and resources should be directed to and will be fulfilled by the lead contact, Dr. Yi Gu.

### Materials availability

This study did not generate new unique reagents.

### Data availability

All data used for figures and analysis in the study are available upon request from the lead contact (Dr. Yi Gu) and will be included upon manuscript acceptance.

## ACKNOWLDEGMENTS

We thank all colleagues in the Gu lab for supporting this work, Daniel Yusufi for assisting with the revision of the manuscript, Dr. Lujia Chen, Farid Shahid, Garret Wang, and Arnav Bandam for coding troubleshoot. This research was supported by the Intramural Research Program of the National Institutes of Health (NIH) to YG (ZIA NS009415). The contributions of the NIH authors were made as part of their official duties as NIH federal employees, are in accordance with agency policy requirements, and are considered Works of the United States Government. However, the findings and conclusions presented in this paper are those of the authors and do not necessarily reflect the views of the NIH or the U.S. Department of Health and Human Services.

## AUTHOR CONTRIBUTIONS

Conceptualization, KZ, YG; methodology, KZ, TM, MQN and YG; investigation, KZ, YM; formal analysis, KZ; writing – original draft: KZ, YG; writing – review & editing: KZ, YG; funding acquisition: YG; project administration: YG; supervision: YG

## Supplementary information

### Materials and Methods

#### Animals

Animal procedures were conducted in accordance with protocol 1524, approved by the Institutional Animal Care and Use Committee (IACUC) at the National Institutes of Health (NIH). Thy1-jRGECO1a (GP8.20)^18^ transgenic mice (C57BL/6J-Tg (Thy1-jRGECO1a) GP8.20Dkim/J, JAX stock #030525) were crossed with C57BL/6J (wild-type, WT) (JAX stock #000664) mice and the heterozygous offspring were used for all experiments except the chemogenetic neuronal inhibition experiment, which used WT mice. Offspring generated by crossing GP5.3 mice^46^ (C57BL/6J-Tg (Thy1-GCaMP6f) GP5.3Dkim/J, JAX stock #028280) with WT mice were used to validate chemogenetic neuronal inhibition. Mice were maintained on a reversed 12-h light/dark cycle, and all experiments were conducted during the dark phase. Animals were housed at 21-23 °C with 40-65% humidity.

#### Experimental setup and procedures

##### Surgical procedures

Mice were anesthetized with isoflurane (VetEquip, 901806) at 3% for induction and approximately 1.3% for maintenance, delivered in oxygen at flow rates of 1 L/min and 0.7 L/min, respectively. Surgery was performed using a stereotaxic system (Kopf Instruments, 1900) equipped with a thermostatic pad and monitoring system (Harvard Apparatus, 50-7220 F) to maintain body temperature at approximately 36.5 °C. After loss of the righting reflex, 0.5 ml of saline (0.9% NaCl, McKesson, 0409-4888-50) and dexamethasone (2 mg/kg, VetOne, 13985-533-03) were administered intraperitoneally (IP). Buprenorphine (1 mg/kg, Zoo-Pharm, Buprenorphine SR-LAB) was then slowly administered subcutaneously for analgesia. In addition, Enroflox100 (10 mg/ml, VetOne, 13985-948-10) was used as an antibacterial cleanser after skull exposure and before skull sealing. At the end of surgery, an additional 0.5 ml of saline was administered. To provide initial stabilization, the skull was coated with n-butyl cyanoacrylate tissue adhesive (Vetbond, 3M, 1469SB). A single-sided stainless steel headplate designed for head fixation was then positioned over the right hemisphere and affixed to the skull using dental acrylic (Metabond, Parkell, S396) to provide long-term stability.

##### Microprism construction

Microprism construction procedures were similar to those described previously^47,48^. A circular cover glass (Warner Instruments, 64-0720) with a diameter of 3 mm was attached to a metal cannula (MicroGroup, 304H11XX). Then, a right-angle microprism (1.5 mm, OptoSigma, RBP3-1.5-8-550), with the hypotenuse surface coated with aluminum, was affixed to the opposite side of the cover glass. All components were assembled using a UV-curable optical adhesive (Thorlabs, NOA81).

##### Microprism implantation surgery

To align with more favorable vasculature^47^, all implantations were conducted on the left hemisphere. A 3-mm diameter craniotomy was performed, centered 3.4 mm lateral to the midline and 0.75 mm posterior to the center of the transverse sinus (approximately 5.4 mm posterior to bregma). A durotomy over cerebellum was then performed following IP injection of mannitol (3 g/kg, Millipore Sigma, 63559). The microprism was subsequently inserted into the transverse sinus and secured to the skull with Vetbond adhesive. Finally, the headplate was positioned on the skull contralateral to the craniotomy and affixed using Metabond.

##### Virus injection

For simultaneous calcium imaging of astrocytes and neurons, Thy1-jRGECO1a offspring mice were unilaterally injected with 200 nl per site of AAV1-pZac2.1-GfaABC1D-ctyo-GCaMP6f (National Eye Institute Viral Core Facility, 2.4 × 10^12^ vg/ml, undiluted). For the chemogenetic neuronal inhibition experiment, WT mice were unilaterally injected with a mixture of AAV5-CaMKIIa-hM4D(Gi)-mCherry (Addgene, #50477: 3 × 10¹^2^ vg/ml, 150 nl, undiluted) and AAV1-pZac2.1-GfaABC1D-cyto-GCaMP6f (150 nl, undiluted) per site. For the astrocytic calcium inhibition experiment, Thy1-jRGECO1a offspring mice were unilaterally injected with a mixture of either AAV9-GfaABC1D-HA-hPMCA2w/b (AAVnerGene, >1 × 10^13^ vg/ml, 100 nl, undiluted) or AAV5-GfaABC1D-HA-WPREs (BioHippo, PT-4504, > 2 × 10^12^ vg/ml, 100 nl, undiluted) and AAV1-pZac2.1-GfaABC1D-cyto-GCaMP6f (200 nl, undiluted) per site. All injections were pressure-administered (∼50 nl/min) via a glass micropipette at two sites in the MEC (0.77 mm anterior to the transverse sinus, 3 mm lateral to bregma, 1.79 mm below the surface of the brain; 0.6 mm anterior to the transverse sinus, 3.36 mm lateral to bregma, 1.42 mm below the surface of the brain) with the mouse’s head tilted 18° upward.

##### Drug administration

For neural inhibition, deschloroclozapine (DCZ)^23^ (HY-42110, MedChemExpress) was dissolved in 1% dimethyl sulfoxide in saline at a concentration of 50 μg/ml and stored at −80°C. Mice received either DCZ (IP, 500 μg/kg, 200 μl) or a saline injection (IP, 200 μl) 30-40 min prior to the start of each imaging session. An interval of 48h was required between consecutive imaging sessions following DCZ administration to avoid residual effects. For depletion of norepinephrine, the selective noradrenergic neurotoxin N-(2-chloroethyl)-N-ethyl-2-bromobenzylamine hydrochloride (DSP4)^22^ (C8417, Sigma-Aldrich) was freshly prepared in saline and administrated as a single injection (IP, 50 mg/kg, 100 μl) 5 days prior to two-photon imaging of astrocytic calcium activity.

##### Histology

Mice were anesthetized with ketamine (200 mg/kg; VetOne, 13985-584-10) and xylazine (20 mg/kg; VetOne, 13985-612-50), then were transcardially perfused with 4% paraformaldehyde (PFA; Electron Microscopy Sciences, 15713) in phosphate-buffered saline (PBS; Corning, 46-013-CM). Brains were carefully dissected and post-fixed in 4% PFA in PBS overnight at 4 °C. Sagittal brain slices (40 μm thick) were prepared using a VT1200S vibratome (Leica Biosystems). Slices were washed in PBS (3 × 10min), then blocked for 1h at room temperature in a solution containing 10% bovine serum albumin (BSA; Millipore Sigma, A3294), 0.5% Triton X-100 (Millipore Sigma, T9284) in PBS. Primary and secondary antibodies were prepared in a solution of 2% BSA, 0.4% Triton X-100 in PBS. Slices were incubated with primary antibodies at 4 °C for 48-72 hours, followed by three 10-min washes in PBS. Then, slices were incubated in secondary antibodies (1:500 dilution) for 1.5-2h at room temperature, followed by another three 10-min washes in PBS. Finally, slices were mounted using mounting medium (Vector Laboratories, H-1000-10). Primary antibodies used include mouse monoclonal IgG1 anti-Reelin (1:1000, Abcam, AB78540), mouse monoclonal IgG2a anti-Calbindin (1:3000, Abcam, AB75524), mouse monoclonal IgG1 anti-HA (1:200, Cell Signaling Technology, 2367), rabbit monoclonal IgG anti-S100β (1:200, Abcam, AB52642), mouse monoclonal IgG1anti-dopamine-beta-hydroxylase^49^ (DBH) (1:400, MilliporeSigma, MAB308) and rabbit anti-DsRed (1:1000, Clontech, 632496). Secondary antibodies included Alexa 647 conjugated goat anti-mouse IgG1 antibody (ThermoFisher Scientific, A-21240), Alexa 647 conjugated goat anti-mouse IgG2a antibody (ThermoFisher Scientific, A-21241), Alexa 647 conjugated goat anti-rabbit IgG antibody (ThermoFisher Scientific, A-32733), and Alexa 568 conjugated goat anti-rabbit antibody (ThermoFisher Scientific, A-11036). Nissl (1:50, Invitrogen, N-21479) staining was performed for 5 minutes on individual slices to label neuronal bodies. Histological slices were imaged along the dorsoventral axis of the MEC using a Zeiss 880 spectral confocal microscope. Cell bodies and noradrenergic neuronal fibers were manually selected and depicted using ImageJ (Fiji, version 1.53q).

##### Virtual reality setup

As described previously, a customized virtual reality (VR) device was employed to project a one-dimensional (1D) virtual environment, dynamically controlled by the locomotion of the mouse^24^. Head-fixed mice were positioned on an air-suspended polystyrene ball (8-inch diameter, Smoothfoam) using the implanted head plate. The ball was mounted on an axle that allowed rotation exclusively along the forward-backward axis, thus restricting movement to a single dimension. The virtual environment was projected onto a hemispherical dome, encompassing approximately 270° of the mice’s visual field. Ball rotation was measured using an optical flow sensor (Paialu, paiModule_10210) equipped with infrared LEDs (DigiKey, 365-1056-ND), enabling real-time control of the virtual environment based on the animal’s locomotion. The optical flow sensor transmitted its output to an Arduino board (Newark, A000062), which converted the motion signal into a digital input for the computer controlling the virtual environment.

A water reward (6 μl) was delivered via a lick tube positioned at a fixed location using a solenoid-controlled valve. Licking was detected using a sensor connected to both the lick tube and the head plate holder. Each lick completed an electrical circuit through the mouse’s body from the tongue to the skull via the implanted head plate. The lick sensor and solenoid valve were controlled by a multifunction I/O DAQ (National Instruments, PCI-6229). The VR environments were created and projected using ViRMEn software (Princeton, version 2016-02-12)^50^. They were rendered in blue and projected through a blue Wratten filter (Kodak, 53-700) to minimize light contamination in the imaging path from the visual display. The VR environments in this study consisted of 1D 10-meter linear tracks with patterned walls and fixed visual cues. Upon reaching the end of the track, mice were instantly teleported back to the starting position of the next run.

To achieve precise alignment between imaging and behavioral data, a voltage signal representing behavioral parameters from the VR system was recorded via the data acquisition system (DAQ). The virtual environments were refreshed at 60 Hz, while the DAQ operated with an input/output sampling rate of 1 kHz. The synchronization voltage was updated at a higher frequency of 20 kHz to ensure temporal precision. Ultimately, behavioral data were resampled to correspond with the imaging frame rate to facilitate accurate synchronization between datasets.

##### Behavior

Following surgery (virus injection and prism implantation), mice were allowed to recover for 5-6 days before water restriction began. During water restriction, mice received 1 ml of water daily. After 2-3 days of water restriction, mice began daily training sessions in a 1-meter track environment to encourage running. Once mice consistently completed more than one run per minute for two consecutive days, they were transferred to a 10-meter track for further training until they became familiar with the track (familiar track, FT), as indicated by high predictive performance (see ‘Predictive licking’ below). Subsequently, mice were transitioned to the novel track (NT) for spatial learning experiments. For experiments validating chemogenetic neuronal inhibition, the training procedure was identical, except that a 4-meter track was used following training on the 1-meter track.

##### Two-photon imaging

For simultaneous astrocytic and neuronal calcium imaging experiments and chemogenetic neuronal inhibition experiments, two-photon imaging was performed using fixed-wavelength 920-nm and 1064-nm Axon lasers (Coherent) and an Ultima Investigator microscope (Bruker) integrated with the VR setup described above (rig 1). For astrocytic calcium inhibition and DSP4 administration experiments, imaging was performed using an Ultima 2Pplus microscope (Bruker) configured with the VR setup described above (rig 2). The tunable and fixed lasers (Coherent Chameleon Discovery NX) were set to excitation wavelengths of 920 nm and 1040 nm, respectively. For pupil diameter recording experiments, imaging was performed using an Ultima Investigator microscope (Bruker) with the same laser configuration as rig 2 (rig 3). Laser scanning was carried out using a resonant galvo scanning system (Cambridge Technology, CRS8K). GCaMP6f and jRGECO1a fluorescence were isolated using bandpass emission filters: 525/25 nm for GCaMP6f and 595/50 nm (rigs 1 and 3) or 620/60 nm (rig 2) for jRGECO1a. Fluorescence detection was performed using GaAsP photomultiplier tubes (Hamamatsu, H10770PB). Functional imaging was performed suing a 16× water-immersion objective (Nikon, MRP07220) with ultrasound transmission gel (Sonigel; refractive index: 1.335989^51^; Mettler Electronics, 1844) serving as the immersion medium.

Parallel alignment between the objective lens and the prism surface was required to maximize imaging quality. To this end, the prism’s anterior-posterior and medial-lateral angles relative to the mouse’s head were measured before imaging. The headplate holder and objective angles were then adjusted daily to align the objective parallel to the prism surface. Black balloon tubing was wrapped around the objective lens and imaging window to block stray light from entering the objective.

Microscope control and image acquisition were performed using Prairie View software (Bruker, version 5.7 or 5.8). Raw data were converted to image files using the Bruker Image-Block Ripping Utility. Imaging was performed at different acquisition rates, with the same image resolution (512 × 512 pixels) and field of view (FOV, 500 µm × 500 µm) across all conditions. For experiments involving excitatory neuronal inhibition, imaging was performed using a single excitation wavelength (920 nm) at 30 Hz. For simultaneous imaging of astrocytic and neuronal calcium activity, interlaced excitation at 920 nm and either 1040 or 1064 nm was used at 15 Hz. For DSP4 administration experiments, dual-plane imaging of MEC layers 1 and 2 was performed using a single excitation wavelength (920 nm) at 10 Hz. Approximately 100 mW of laser power was used at each excitation wavelength. Imaging and behavioral data were synchronized as described above. Due to technical issues, imaging data could not be successfully acquired from one mouse on day 2 in the NT during the simultaneous astrocytic and neuronal imaging experiment. This session was included in the behavioral analysis but excluded from the imaging analysis.

##### Pupillometry

The left pupil was recorded using a Blackfly S USB camera (Teledyne FLIR, 0.4 MP B&W Blackfly S USB 3.0) equipped with a 50-mm fixed-focal-length lens (Fujinon, HF50XA-5M) at 15 Hz (720 × 540 pixels). Recordings were acquired using a custom Python script utilizing the Teledyne Spinnaker SDK. TTL pulses sent from the Blackfly camera to the Bruker computer were used to synchronize pupil videos with imaging and VR data (track position, reward delivery, and licking). To integrate the pupil camera into the VR system, a 1.5-inch hole was cut in the left side of the VR dome using a hole saw. The hole was positioned near the edge of the viewable area and roughly perpendicular to the mouse to minimize interference with the mouse’s view of the virtual environment while maximizing head-on visibility of the pupil. Infrared back-illumination from the two-photon laser alone provided sufficient illumination of the pupil and contrast with the surrounding eye structures, and no additional infrared lighting was used^52^.

Following acquisition, frames were extracted from the video and cropped around the pupil. A median filter was applied using the “medfilt2” function from the MATLAB Image Processing Toolbox to reduce interference from whiskers and other hairs intersecting the pupil while preserving pupil edges. Grayscale images were segmented into multiple brightness levels using Otsu’s method, implemented with the “multithresh” function from the MATLAB Image Processing Toolbox. Because back-illumination from the two-photon laser made the pupil the brightest part of the eye, pixels in the highest brightness level were considered to belong to the pupil. In some cases, infrared light leaking from the head-fixation site remained visible in the frame. Bright pixel clusters centered outside the expected range of pupil movement were therefore excluded from pupil detection. Pupil diameter was determined by fitting an ellipse to the detected pupil pixels using the “regionprops” function from the MATLAB Image Processing Toolbox and taking the major-axis length, in pixels, as the pupil diameter. Frames containing blinks or poorly detected pupils were excluded if the fitted ellipse had a major-to-minor axis ratio greater than 1.15. Missing pupil diameter values were then interpolated. Pupil diameters were normalized between 0 and 1.

#### Quantification and statistics analysis

##### Predictive licking

To quantify predictive licking, the licks of each data point were calculated along the track. We first counted licks occurring within the 10 cm immediately preceding the reward location on each run, defining these as “pre-reward licks.” For the rest of the track (excluding licks within 60 cm right after reward), lick counts were calculated in 10-cm sliding windows with a 1-cm step size. For each run, we then determined the percentage of sliding windows in which the lick count was lower than the corresponding pre-reward lick count. The predictive licking value was calculated as the average of this percentage across all runs. To eliminate the influence of edge effects on behavioral performance, the first 50 cm and the final 100 cm of the track were excluded from this analysis.

##### Raw imaging data processing

Raw imaging data were down sampled threefold by applying a rolling average across every three consecutive frames and processed as previously described using published MATLAB scripts^48^. Motion correction was performed using a cross-correlation-based rigid alignment method. Regions of interest (ROIs, active cells) corresponding to astrocytes were identified using principal component analysis combined with independent component analysis^53^. Neuron ROIs were identified using Suite2p (v0.12.0)^54^. For chemogenetic neuronal inhibition experiments, the same neural ROIs in the same FOV before and after chemogenetic inhibition were analyzed. The ROIs were manually selected because Suite2p could not reliably detect neurons with markedly reduced activity after DCZ administration. To exclude artifacts in astrocytic ROIs detection caused by light leakage, we removed ROIs with small areas (< 100 pixels) or extreme shapes from further analysis. Extreme shapes were defined by a major-to-minor axis ratio greater than 5 for the ellipse with the same normalized second central moments as the ROI. The fractional change in fluorescence (ΔF/F) was calculated as (F(t) – F₀(t)) / F₀(t), where F₀(t) is the baseline. Significant calcium transients for each cell (neuron and astrocyte) were identified using amplitude and duration thresholds, maintaining a 1% false-positive rate^55^. In addition, significant astrocytic transients lasting less than 0.5s were excluded^13^. Only significant transients meeting these criteria were included in the final ΔF/F traces used for all subsequent analyses.

The mean ΔF/F for each cell was computed as a function of position along the track using 5-cm spatial bins. Time points at which the mouse’s speed fell below a threshold were excluded, except when analyzing locomotion-induced activity. The speed threshold was determined by constructing a 100-bin histogram of all positive instantaneous velocities and setting the threshold to twice the midpoint value of the first bin (approximately 1% of the maximum speed).

##### Cross-session cell alignment

Selected imaging sessions (FT and day 1 in the NT, before learning: day 1 in the NT and after learning: day 7 or days 6 and 7 in the NT) for a given mouse were aligned pairwise, as previously described^56^, to identify common cell pairs between each pair of sessions. Pairwise alignments were combined to generate the full set of possible cell alignments across the imaging days. These possible alignments were manually checked to determine the set of cells identified across the imaging sessions.

##### Locomotion onset detection

To detect the onset of mouse movement, the mouse’s speed was first smoothed using a Gaussian filter (parameter value of 4 frames), followed by the identification of segments in each session where the speed was consistently below 2 cm/s. The last data point of each segment was defined as the movement onset. A minimum interval of 10s was set between consecutive movement onsets to eliminate the influence of nearby movement-induced astrocyte activity^57^.

#### Models to predict astrocytic calcium activity

##### Instantaneous model

To quantify the relationship between astrocytic activity and instantaneous pupil diameter or running speed, we calculated the Pearson correlation between the astrocytic population activity trace and each behavioral trace (pupil diameter or running speed) across corresponding time points within each imaging session.

##### Multi-timepoint expanded linear regression

To account for the possibility that astrocytic calcium activity is more strongly associated with behavioral events occurring before or after a given time point, we used a dilated behavioral variant of linear temporal regression^21^. Population-averaged astrocytic calcium activity in each imaging session was modeled using pupil diameter and running speed during the same session. For each time point, behavioral values surrounding the time point to be predicted were averaged within temporally expanding bins, with bin widths increasing exponentially with temporal distance from a given time point being predicted. Specifically, bin widths increased from 1 to 2, 4, 8 frames, and so forth, yielding an effective temporal window of 17s (256 time points at a sampling rate of 15 Hz). This temporal expansion was performed separately in the forward (+17s) and backward (-17s) temporal directions to assess whether future or past behavioral activity better predicted astrocytic calcium signals. The resulting vector of temporally dilated regressors was then used to predict the population-averaged astrocytic activity through linear regression implemented with the MATLAB ‘glmfit’ function. Model performance was evaluated using fivefold cross-validation within each imaging session to minimize overfitting. Predictive performance was quantified as the correlation between the model-predicted and observed astrocytic activity, computed across the five cross-validated segments spanning the entire session.

#### Spatial field distribution

To identify significant spatial fields, defined as regions along the track with reliably elevated activity, the mean ΔF/F was compared with a null distribution generated via temporal shuffling, as previously described^48^. For each shuffle, the ΔF/F time series was split at a random time point within 5% and 95% of the whole trace, and the two segments were swapped, preserving the original spatial positions of each time point. Mean ΔF/F across space was then recalculated for each shuffle. A spatial field was defined as a contiguous region of at least three consecutive 5-cm bins (or two bins at the track boundaries) in which the observed mean ΔF/F exceeded the 80^th^ percentile of the corresponding values from 1,000 shuffles. Additionally, a minimum of 10% of runs were required to exhibit a significant calcium transient within the field.

To characterize spatial field distributions across the population, the spatial field locations of each neuron on a given day were represented as a binary vector of length 200, corresponding to 200 spatial bins along the 1,000-cm track with a bin width of 5 cm. Each element in the vector was assigned a value of 1 if the corresponding spatial bin was part of a significant spatial field, and 0 otherwise. These binary vectors were assembled into a two-dimensional matrix M (number of neurons × number of spatial bins), capturing the spatial field distribution across all recorded neuron s for that day.

#### Within-day consistency

The within-day consistency of a neuron was calculated as described previously^58^. For each neuron, the spatially binned mean ΔF/F trace from each run along the track was correlated with the corresponding trace from all other individual runs. The average of these pairwise correlation coefficients were computed to quantify the within-day consistency of that neuron.

#### Position decoding

Position decoding was performed by dividing the imaging data into template (odd-numbered runs) and testing (even-numbered runs) datasets, as previously described^24^. For the template data, mean ΔF/F traces were computed using 5-cm spatial bins and averaged across runs for each cell. These traces were assembled into a template matrix with dimensions of the number of cells × the number of spatial bins. For each time point in the testing data, the ΔF/F activity vector across all cells was correlated with the template matrix across spatial bins. The decoded position was assigned as the spatial bin with the highest correlation value. Decoding accuracy was the percentage of correctly decoded track positions, which was within 5 bins from the spatial bin of the real position. The first and last spatial bins of the track were considered adjacent for this calculation. To avoid artifacts due to inconsistent behavior, data from the first and last 10 bins of the track were excluded. In addition, decoding was performed using 100 randomly sampled subsets of 25 cells per FOV, and decoding accuracy was averaged across 100 subsets to yield the final performance metric for each FOV.

#### Speed score/speed cell identification

Speed scores were calculated and positively and negatively modulated speed cells were identified as described previously^59,60^. First, each neuron’s temporal ΔF/F trace and the mouse’s 1D position were smoothed using Gaussian filters with widths of 0.4s and 0.8s, respectively. The extreme instantaneous running speed (less than zero and greater than 100 cm/s) were excluded. Then, speed tuning curves for each imaging session were generated by calculating histograms of calcium events normalized by the temporal duration within each 10 cm/s speed bin. Prior to assessing speed modulation, a speed filter was applied to restrict the analysis to periods when the animal’s locomotion speed was between 6 cm/s and the mean speed of the highest 10 cm/s bin in which the animal spent more than 30s. The raw speed score of a given neuron was calculated as the Pearson correlation coefficient between the neuron’s temporal ΔF/F trace and the corresponding speed trace. The absolute speed score was the absolute value of the raw speed score. This calculation was conducted daily. Next, chance-level statistics were established by randomly time-shifting each neuron’s temporal ΔF/F along the animal’s path, preserving the overall temporal ΔF/F structure while disrupting temporal alignment. This shuffling procedure was repeated 1,000 times to generate a null distribution of speed scores. Shuffled speed scores from all neurons across all FOVs and imaging days were pooled to generate an overall shuffled speed score distribution. Neurons were classified as positively modulated speed cells if their speed score exceeded the 99^th^ percentile of the overall shuffled speed score distribution, and as negatively modulated speed cells if their speed score was below the 1^st^ percentile. Speed cell identification was conducted daily.

#### Cue cell identification

To classify cue cells, cue scores of individual neurons were calculated as described previously^29^. Neural activity was first shifted along the track to maximize its correlation with a cue template. The cue template was a binary vector in which ones and zeros denoted track regions with and without cues, respectively. For each cue, a cue zone was defined to include the cue itself as well as adjacent regions extending by half of the cue width on both sides. Within each cue zone, the correlation between the shifted activity profile and the cue template was computed, and these correlations were averaged to yield the cue score for the neuron. To assess statistical significance, 200 shuffled cue scores were generated for each neuron using the same procedure, but with cue locations randomly permuted in the cue template. Shuffled cue scores from all neurons across all fields of view and imaging days within a given environment were pooled to form a null distribution of cue scores. A neuron was classified as a cue cell if its cue score on a given day exceeded the 95^th^ percentile of this pooled shuffled distribution. Cue scores were calculated separately for left-side cues, right-side cues, and cues on both sides of the track, and a neuron was classified as a cue cell if it met the criterion for any cue type. Cue cell identification was performed independently for each day and was used to exclude cue cells from the putative grid cell population (see ‘Grid cell identification’).

#### Grid cell identification

Putative grid cells were identified daily according to the following criteria^61,62^. (1) The neuron exhibited at least two distinct spatial fields along the track. (2) The number of transitions between in-field and out-of-field regions exceeded L/(5w), where L denotes the track length and w denotes the mean spatial field width of the neuron’s response. (3) The width of the largest field was less than 5w. (4) At least 30% of spatial bins were classified as either in-field or out-of-field bins. (5) The ratio of mean ΔF/F during in-field periods to that during out-of-field periods was ≥2. (6) The neuron was not classified as a cue cell on the same recording day.

#### Correlation between neural activity and speed

To compute the correlation between neuronal population activity and the mouse’s running speed, temporal ΔF/F traces and the mouse’s one-dimensional position were smoothed using Gaussian filters with widths of 0.4s and 0.8s, respectively. Time points with instantaneous running speeds below 0 cm/s or above 100 cm/s were excluded. Neuronal activity was averaged across neurons, and the correlation between the resulting population activity trace and running speed was calculated for each imaging session. To generate a null distribution of correlations, we randomly permuted the time points of the activity of the population trace 1,000 times for each session and calculated their correlation with running speed for each permutation.

#### Percentage of active neurons at different speeds

To calculate the percentage of active neurons with increasing speed, the relationship between mouse speed and population neural activity was quantified for each imaging session as described previously^27^. The first 10,000 frames of each session were used so that each mouse was analyzed for the same length of time. Time points with instantaneous running speeds below 0 cm/s were removed. Both temporal ΔF/F and speed were discretized into 500-ms time bins, within which the occurrence of calcium events was assessed. Population activity was defined as the percentage of active neurons relative to the number of total neurons in each time bin, while the animal’s average running speed was computed over the same bins. To quantify the correlation between this percentage and speed, running speeds were grouped into 1 cm/s bins. The mean speed and mean percentage of active neurons were calculated for each bin, and the correlation between these two measures was computed across bins for each session. To generate the shuffled correlation distribution, we randomly permuted the mean percentages of active neurons across speed bins 1,000 times for each session and calculated their correlation with the mean speed in the corresponding speed bins for each permutation.

#### Speed regression model

To remove the component of calcium activity linearly associated with running speed, we fitted a separate ordinary least-squares regression model^30^ for each neuron using the MATLAB function ‘fitlm’, with calcium activity as the response variable and speed as the predictor, including an intercept. To maintain the mean of original neuronal activity, the speed-regressed activity contained the residuals (calculated as the observed activity minus the fitted values) plus the original mean ΔF/F of each neuron.

#### Statistical analysis

Image processing was conducted using MATLAB (MathWorks, version R2015aSP1) codes and Suite2p (v0.12.0), as cited above. Data analysis was performed using ImageJ (Fiji, version 1.53q), MATLAB (MathWorks, versions R2015aSP1 and 2022a). Linear associations were assessed using Pearson’s correlation coefficient. For unpaired comparisons (for example, control vs. inhibition group mice), unpaired Student’s *t*-tests were used when the data in each group were approximately normally distributed; otherwise, Wilcoxon rank-sum tests were used. For paired comparisons (for example, comparisons between different features of the same FOVs), paired Student’s *t*-tests were used when the paired differences were approximately normally distributed, whereas Wilcoxon signed-rank tests were used when the paired differences deviated from normality. Normal distribution was tested using MATLAB function ‘lillietest’. Two-way repeated-measures ANOVA were performed for multiple comparisons. Correlation tests, *t*-tests, and Wilcoxon tests were two-tailed. *P* values of 0.05 or less were considered significant (\**P* ≤ 0.05, \*\**P* ≤ 0.01, \*\*\**P* ≤ 0.001, \*\*\*\**P* ≤ 0.0001). In all violin plots, horizontal line represents mean and black circle represents median. Violins represent the kernel density estimation of the data. Data are presented as mean ± standard error of the mean (s.e.m.). All the statistical test results are listed in Extended Data Table 1.

---

**Extended Data Fig. 1.**
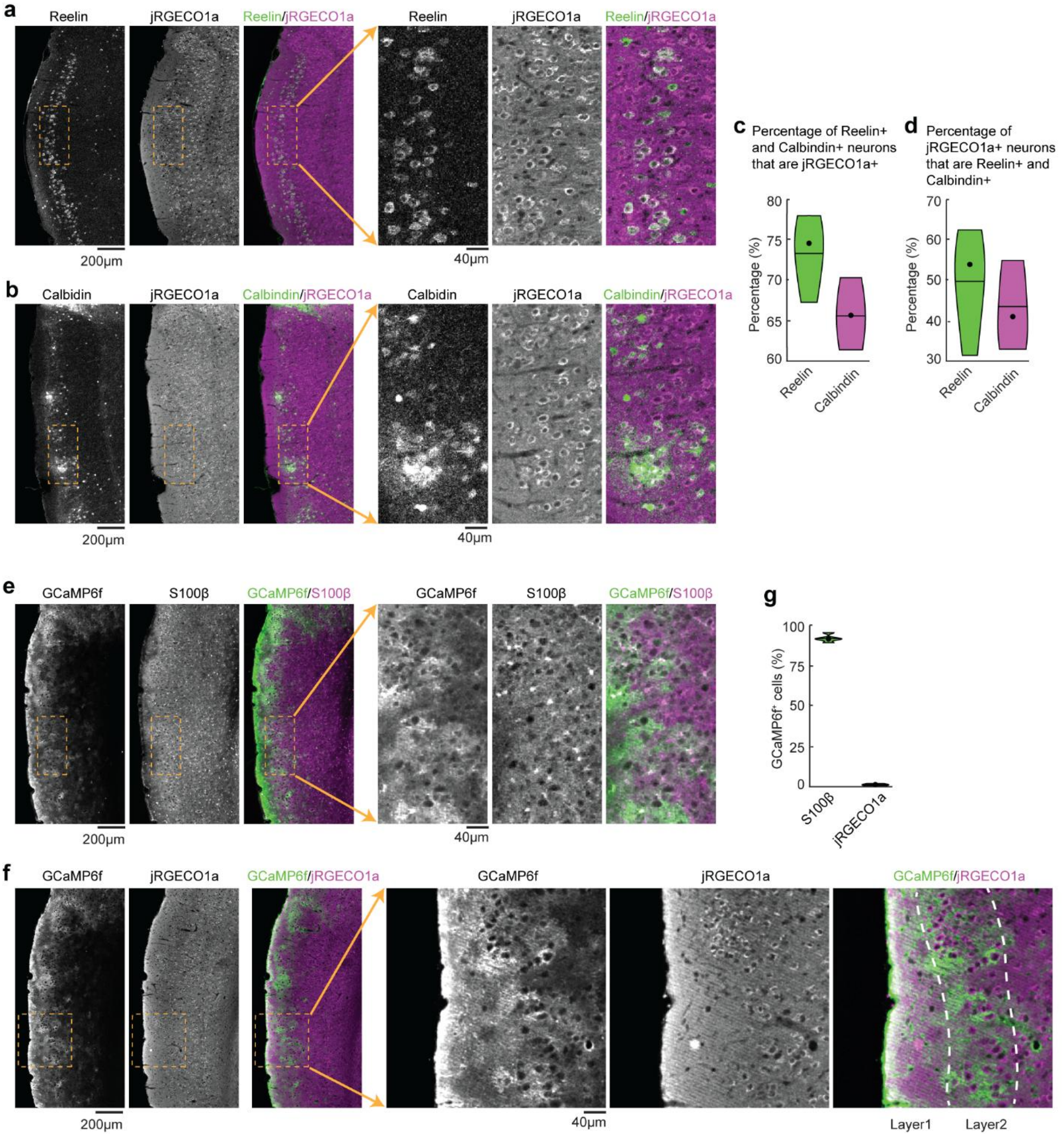
Histological staining confirms fluorescent indicator expression in astrocytes and neurons. **a**, Representative images showing reelin staining in the MEC of jRGECO1a mice (left) and a magnified view of the boxed region in the left image (right). **b,** Representative images showing calbindin staining in the MEC of jRGECO1a mice (left) and a magnified view of the boxed region in the left image (right). **c,** Percentages of reelin^+^ and calbindin^+^ neurons expressing jRGECO1a. **d,** Percentages of jRGECO1a^+^ neurons expressing reelin or calbindin. **e,** Representative images showing colocalization of the astrocyte marker S100β with astrocyte-specific GCaMP6f in the MEC (left) and a magnified view of the boxed region in the left image (right). **f,** Representative images showing colocalization of astrocyte-specific GCaMP6f with neuron-specific jRGECO1a in the MEC (left) and a magnified view of the boxed region in the left image (right, the white dashed lines indicate the boundaries of layer 2 of the MEC). **g,** Percentages of S100β^+^ and jRGECO1a ^+^ cells that are GCaMP6f^+^ (*n* = 5 slices from 5 mice).

**Extended Data Fig. 2.**
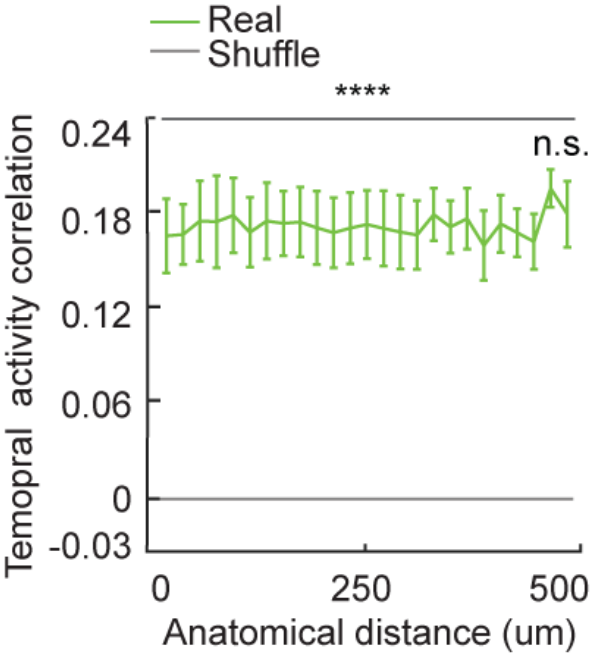
Distance dependence of pairwise correlation of astrocytic activity. Pairwise temporal correlations of astrocytic activity as a function of anatomical distance (*n* = 5 sessions from 5 mice, Pearson correlation between real correlation and anatomical distance, *P* = 0.461; Two-way repeated-measures ANOVA comparing real and shuffled correlations, *P* = 5.6 × 10^−49^). Shuffled correlations were generated by randomly permuting the time points of the astrocytic calcium activity traces and recomputing pairwise correlations. This procedure was repeated 1,000 times and the resulting correlations were averaged. \*\*\*\**P* ≤ 0.0001, n.s., not significant. Error bar represents mean ± s.e.m. Statistical test results are listed in Extended Data Table 1.

**Extended Data Fig. 3.**
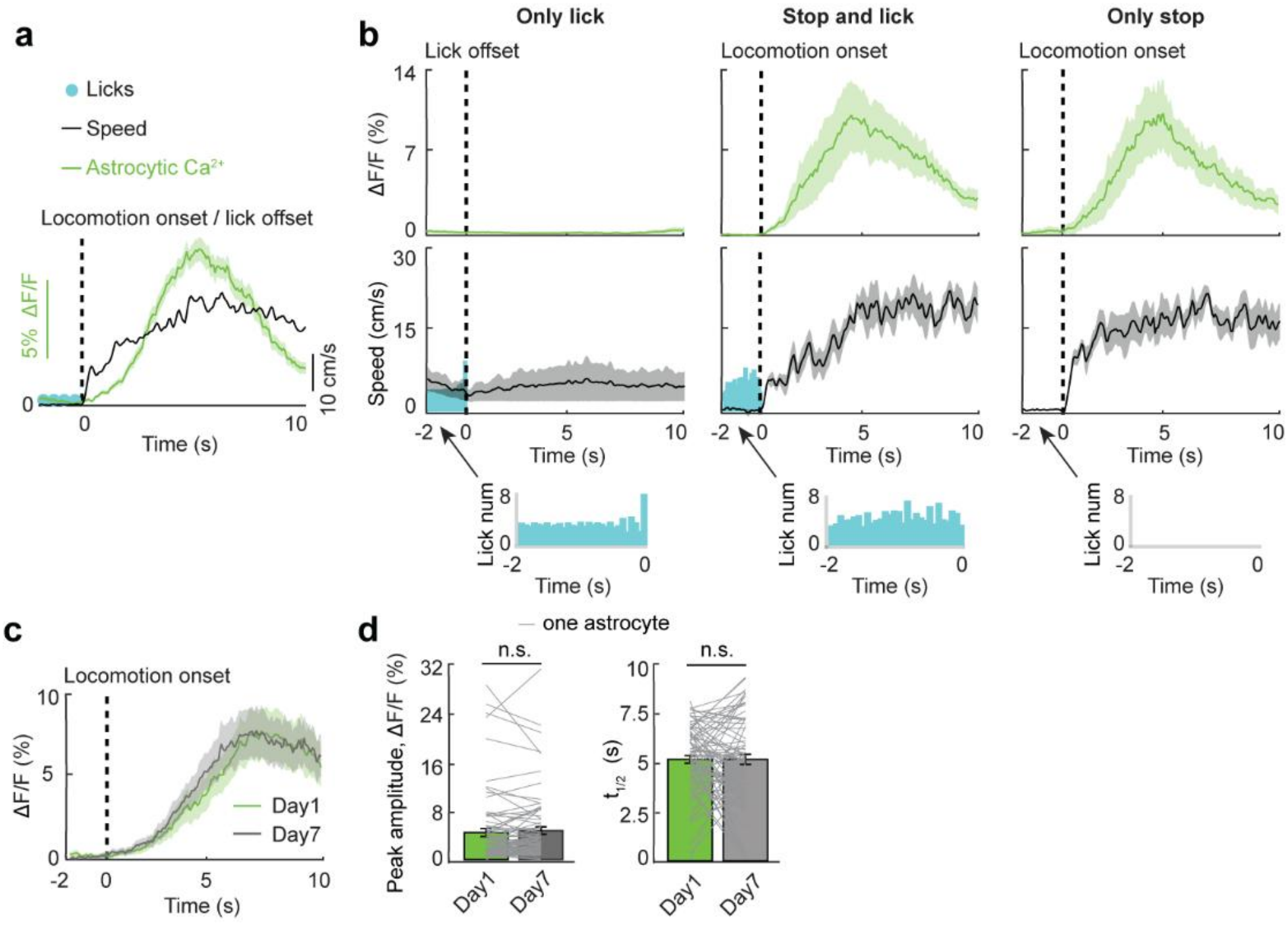
Astrocytic activity is independent of licking and learning experience. **a**, Schematic of astrocyte population activity (*n* = 80 astrocytes) and speed aligned to locomotion onset or lick offset. Lick offset was generally aligned to locomotion onset. **b,** Astrocyte population activity in three conditions: licking without a transition from quiescence to locomotion (left), licking followed by locomotion onset (middle), and locomotion onset without prior licking (right). *n* = 8 sessions from 5 mice containing all three conditions. Histograms represent the temporal distribution of licks (i.e., lick count over time) before lick offset or locomotion onset. **c,** Locomotion-onset-associated astrocytic calcium activity of the same astrocytes (All locomotion events in each astrocyte were averaged) on day 1 and day 7 in the NT. **d,** Comparisons of peak amplitude (left, *P* = 0.052, Wilcoxon signed rank test) and t₁/₂ (right, *P* = 0.332, Paired student’s t-test) of locomotion-onset-associated astrocytic calcium activity on day 1 and day 7 in the NT (*n* = 81 astrocytes from 5 mice). Gray line: one astrocyte. n.s., not significant. Shading and error bar represent mean ± s.e.m. Statistical test results are listed in Extended Data Table 1.

**Extended Data Fig. 4.**
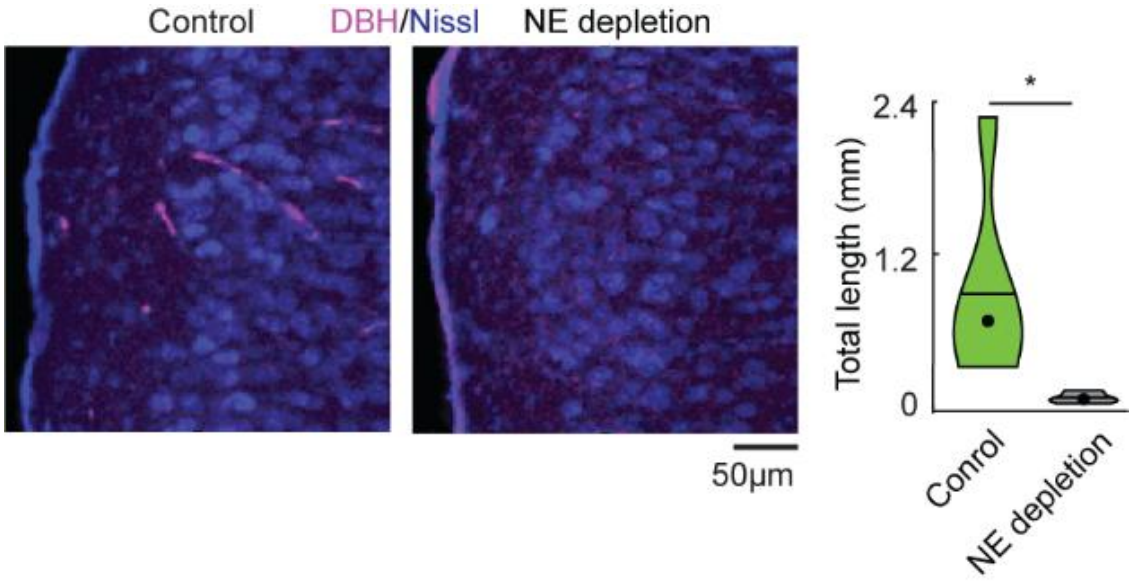
Immunohistological validation of norepinephrine depletion. Representative images showing dopamine β-hydroxylase (DBH) and Nissl staining (left) and quantification of total length of DBH^+^ axons in the dorsal MEC (right) (*n* = 6 slices from 2 mice, *P* = 0.020, Unpaired student’s t-test). \**P* ≤ 0.05. Data is represented as mean ± s.e.m. Statistical test results are listed in Extended Data Table 1.

**Extended Data Fig. 5.**
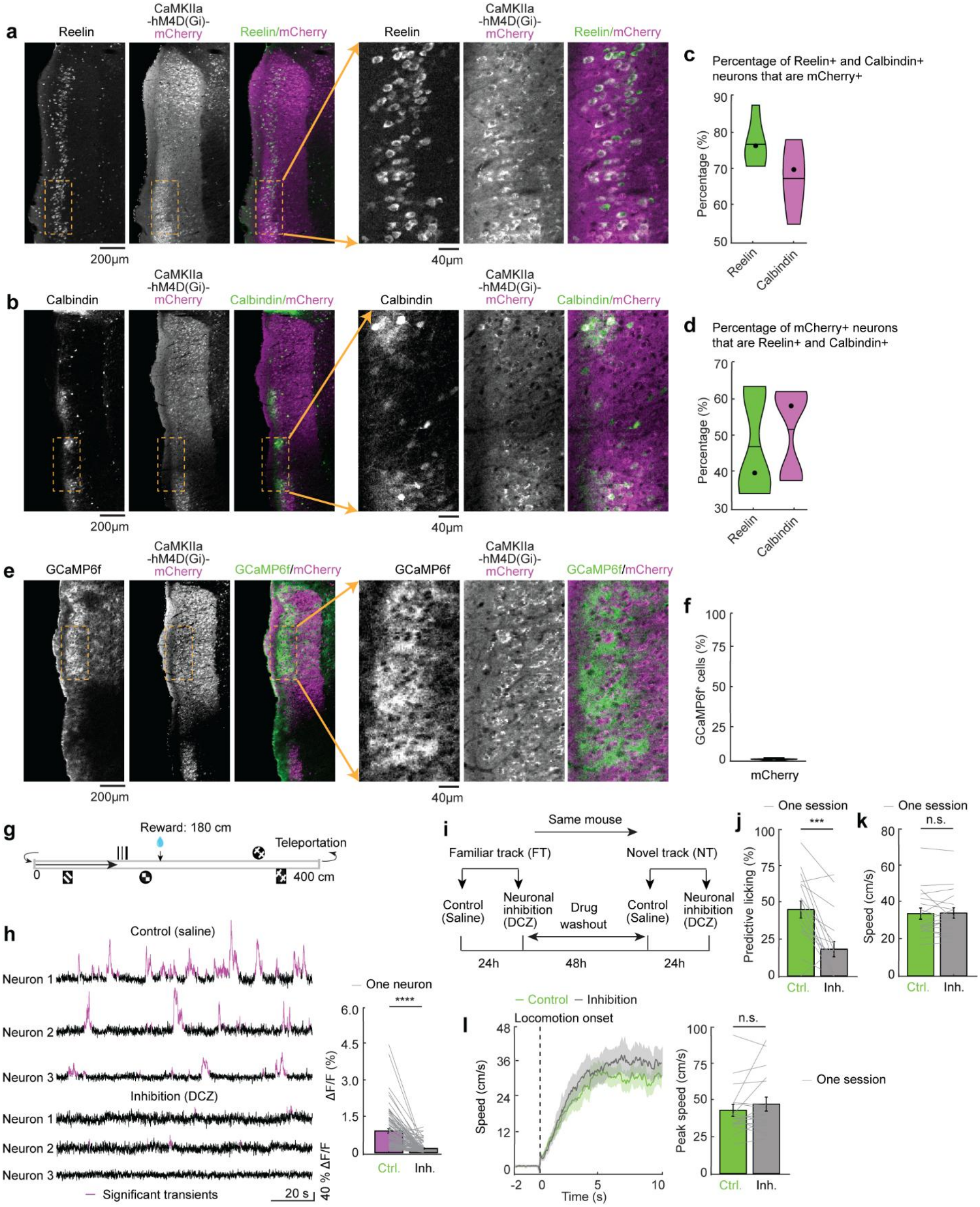
Validation of neural inhibition strategy and effects. **a**, Representative images showing colocalization of reelin^+^ with CaMKIIa-hM4D(Gi)-mCherry^+^ neurons in the MEC (left) and a magnified view of the boxed region in the left image (right). **b,** Representative images showing colocalization of calbindin^+^ with CaMKIIa-hM4D(Gi)-mCherry^+^ neurons in the MEC (left) a magnified view of the boxed region in the left image (right). **c,** Percentages of CaMKIIa-hM4D(Gi)-mCherry^+^ neurons that are reelin^+^ or calbindin^+^ (*n* = 5 slices from 5 mice). **d,** Percentages of reelin^+^ and calbindin^+^ neurons that are CaMKIIa-hM4D(Gi)-mCherry^+^ (*n* = 5 slices from 5 mice). **e,** Representative images showing colocalization of astrocyte-specific GCaMP6f with CaMKII-hM4Di-mCherry in the MEC (left) and a magnified view of the boxed region in the left image (right). **f,** Percentage of CaMKIIa-hM4D(Gi)-mCherry^+^ neurons that are GCaMP6f^+^ (*n* = 5 slices from 5 mice). **g,** Schematic of a 4-meter VR track for *in vivo* two-photon imaging to validate excitatory neuronal inhibition. **h,** Significant calcium transients of the same three example neurons (left) and comparison of temporally averaged activity (ΔF/F) of all same neurons between the control and inhibition groups (right, *n* = 86 neurons from 2 sessions of one mouse, *P* = 3.6 × 10^−13^, Wilcoxon signed-rank test, gray line: one neuron). **i,** Schematic of task design for the neuronal inhibition experiment. **j,** Comparison of predictive licking between the control and inhibition groups (*n* = 18 sessions from 5 mice, *P* = 0.000163, Paired student’s t-test, gray line: one session). **k,** Comparison of mouse running speed between the control and inhibition groups (*n* = 18 sessions from 5 mice, *P* = 0.835, Paired student’s t-test, gray line: one session). **l,** Mouse running speed following locomotion onset (left) and comparison of peak speed (right, *n* = 18 sessions from 5 mice, *P* = 0.327, Wilcoxon signed-rank test, gray line: one session). \*\*\**P* ≤ 0.001, \*\*\*\**P* ≤ 0.0001, n.s., not significant. Shading and error bar represent mean ± s.e.m. Statistical test results are listed in Extended Data Table 1.

**Extended Data Fig. 6.**
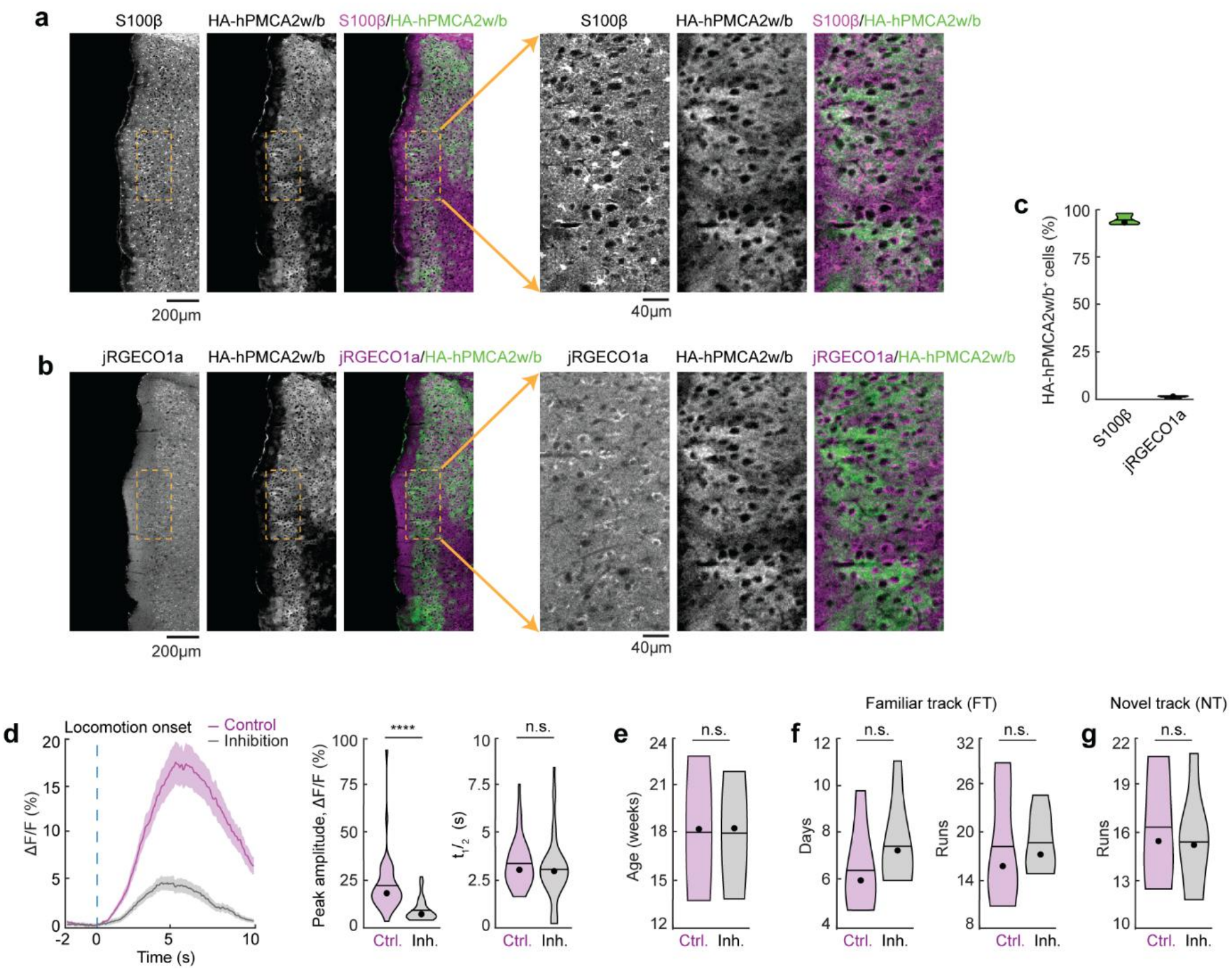
Validation of astrocytic calcium inhibition and comparisons of mouse age and training exposure. **a**, Representative images showing colocalization of the astrocyte marker S100β with HA-hPMCA2w/b (left) and a magnified view of the boxed region in the left image (right). **b,** Representative images showing colocalization of jRGECO1a with HA-hPMCA2w/b (left) and a magnified view of the boxed region in the left image (right). **c,** Percentages of HA-hPMCA2w/b^+^ cells in jRGECO1a^+^ and S100β^+^ cells (*n* = 7 slices of 4 mice). **d,** Locomotion-onset-associated astrocytic calcium activity (left) and comparisons of peak amplitude and t₁/₂ (right, control: *n* = 43 sessions from 6 mice; inhibition: *n* = 46 sessions from 7 mice, *P* = 3.0 × 10^−9^ for peak amplitude and *P* = 0.242 for t_1/2_, Wilcoxon rank-sum test). **e,** Age of mice at the start of learning in the NT (*P* = 0.983). **f,** Number of training days (left, *P* = 0.348) and runs per day (right, *P* = 0.880) in the FT. **g,** Number of runs per day in the NT (*P* = 0.632). For **e**-**g**: control: *n* = 6 mice; inhibition: *n* = 7 mice, Unpaired student’s t-test. \*\*\*\**P* ≤ 0.0001, n.s., not significant. Shading represents mean ± s.e.m. Statistical test results are listed in Extended Data Table 1.

**Extended Data Fig. 7.**
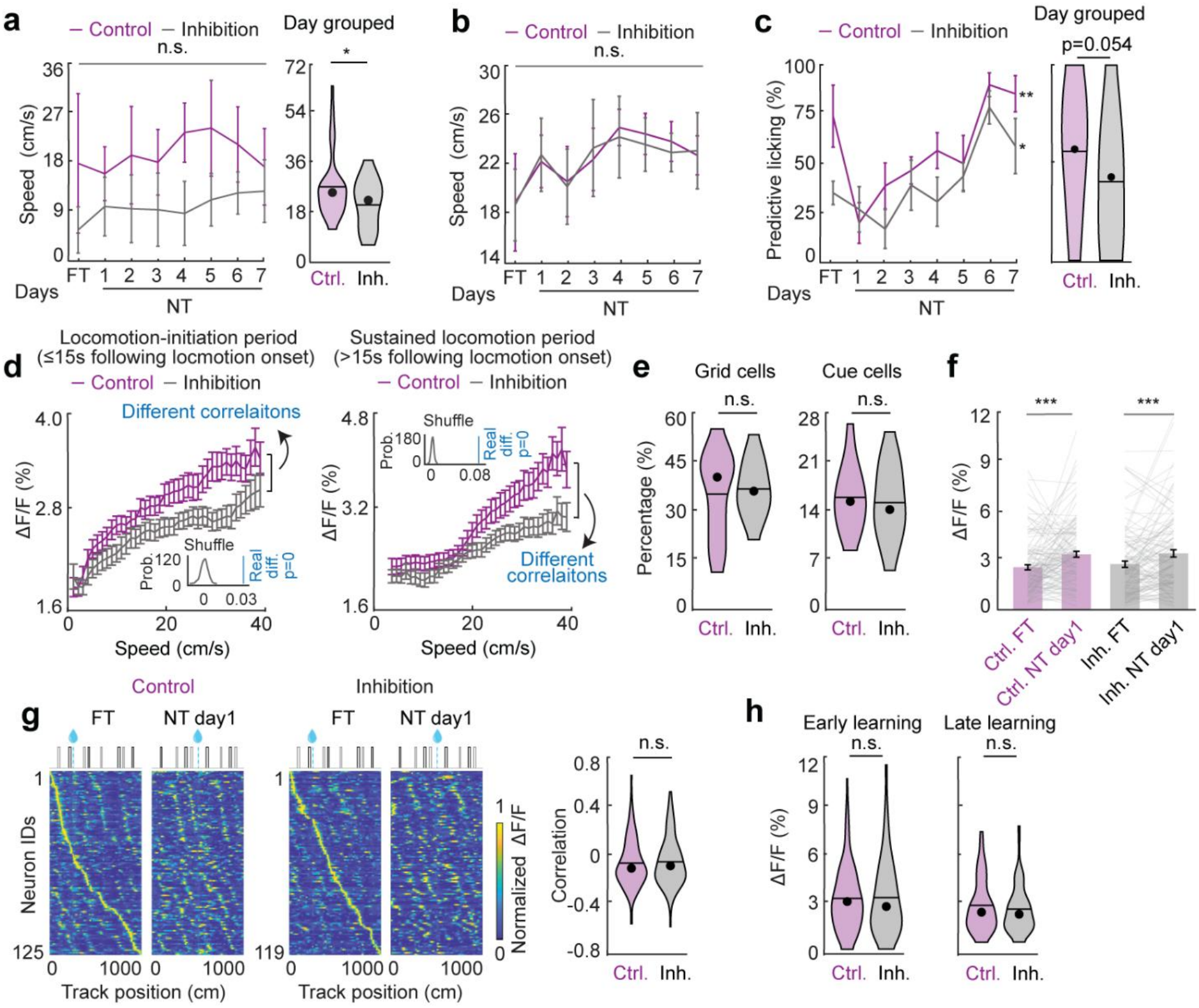
Additional behavioral and neural effects of astrocytic calcium inhibition. **a**, Running speed of mice across days (left, control: *n* = 6 mice; inhibition: *n* = 7 mice, *P* = 0.276, Two-way repeated-measures ANOVA) and averaged across all days (right, control: *n* = 48 sessions from 6 mice × 8 days; inhibition: *n* = 56 sessions from 7 mice × 8 days, *P* = 0.031, Wilcoxon rank-sum test). **b,** Running speed of mice across days in speed-matched sessions (control: *n* = 3-5 mice per day; inhibition: *n* = 3-5 mice per day, *P* = 0.434, Two-way repeated-measures ANOVA). **c,** Predictive licking in the FT and NT across days (left, control: *n* = 3-5 mice per day, *P* = 0.002; inhibition: *n* = 3-5 mice per day, *P* = 0.022, Pearson correlation between predictive licking and learning days in the NT) and averaged across all days (right, control: *n* = 34 sessions from 5 mice; inhibition: *n* = 36 sessions from 7 mice, *P* = 0.054, Unpaired student’s t-test) in speed-matched sessions. **d,** Neural population activity as a function of running speed during the locomotion initiation period (left) and the sustained-locomotion period (right), showing the difference in the correlation between neural activity and running speed between the speed-matched control and inhibition groups. Insets, comparisons of the observed difference in correlations (Real diff.) with the null distribution generated from 1,000 permutations of neural activity (Shuffle). *P* indicates the proportion of shuffled differences greater than the observed difference. *P* = 0 for both periods. Control: *n* = 31 sessions from 5 mice; inhibition: *n* = 30 sessions from 6 mice. **e,** Percentages of putative grid cells (left, *P* = 0.916, Wilcoxon rank-sum test) and cue cells (right, *P* = 0.534, Unpaired student’s t-test) in speed-matched sessions. Control: *n* = 34 sessions from 5 mice; inhibition: *n* = 36 sessions from 7 mice. **f,** Temporally averaged activity (ΔF/F) of neurons tracked during both the FT and NT day 1 (control: *n* = 125 neurons from 4 mice, *P* = 0.000607, Wilcoxon signed-rank test; inhibition: *n* = 119 neurons from 4 mice, *P* = 0.000565, Paired student’s t-test, gray line: one neuron). **g,** Left and middle: mean ΔF/F of neurons tracked during both the FT and NT day 1, sorted by their peak activity locations in the FT. Each row represents one neuron, with its activity normalized between 0 and 1. Right: comparison of the control and inhibition groups for correlations between mean ΔF/F of individual neurons across track positions in the FT and on day 1 in the NT (control: *n* = 125 neurons from 4 mice; inhibition: *n* = 119 neurons from 4 mice, *P* = 0.718, Wilcoxon rank-sum test). **h,** Temporally averaged activity (ΔF/F) of neurons tracked during both early and late learning. Comparisons between control and inhibition groups are shown for early (left, *P* = 0.749, Wilcoxon rank-sum test) and late (right, *P* = 0.364, Wilcoxon rank-sum test) learning. Control: *n* = 125 neurons from 4 mice; inhibition: *n* = 119 neurons from 4 mice. \**P* ≤ 0.05, \*\**P* ≤ 0.01, \*\*\**P* ≤ 0.001, n.s., not significant. Error bar represents mean ± s.e.m. Statistical test results are listed in Extended Data Table 1.

**Extended Data Table 1.**
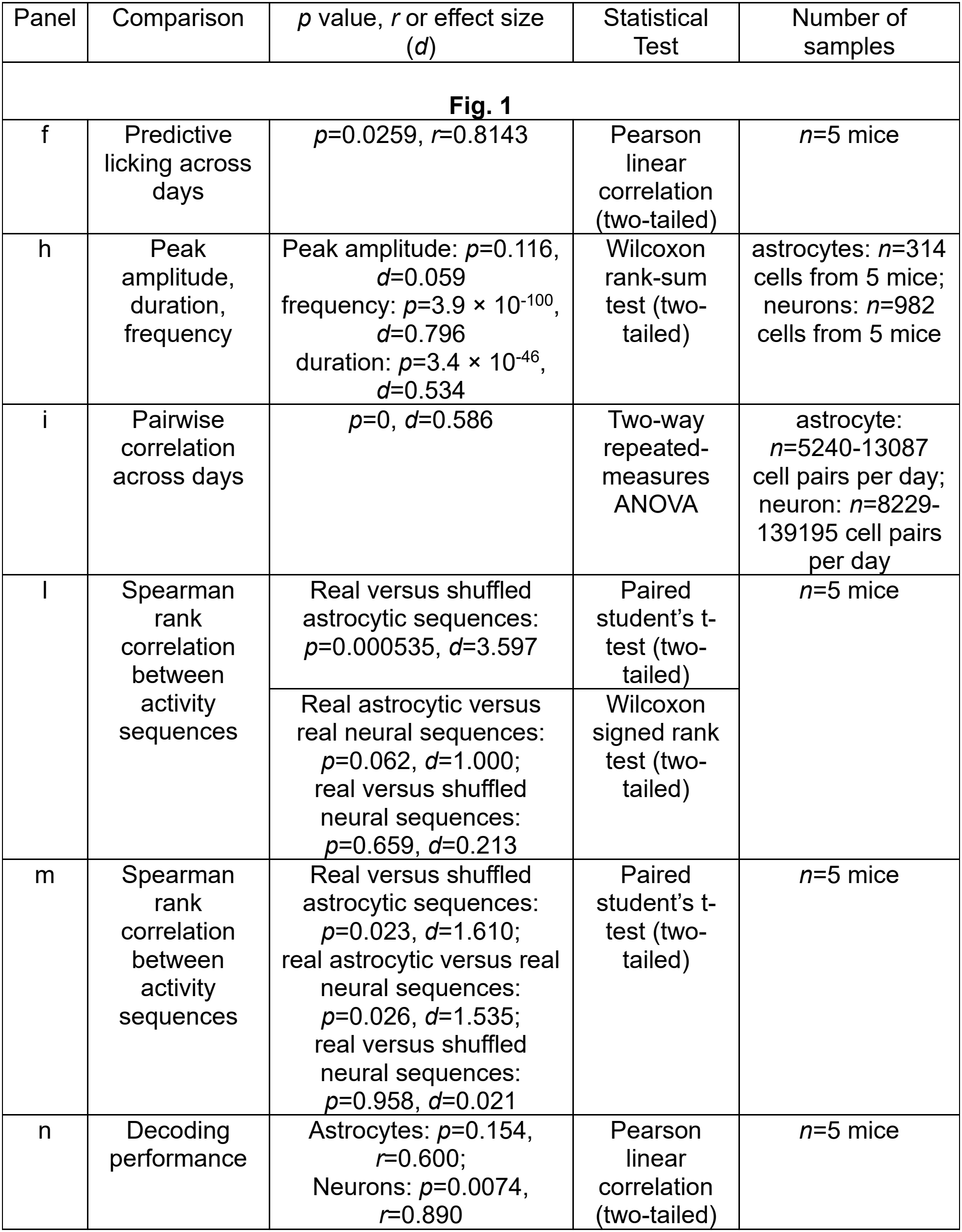
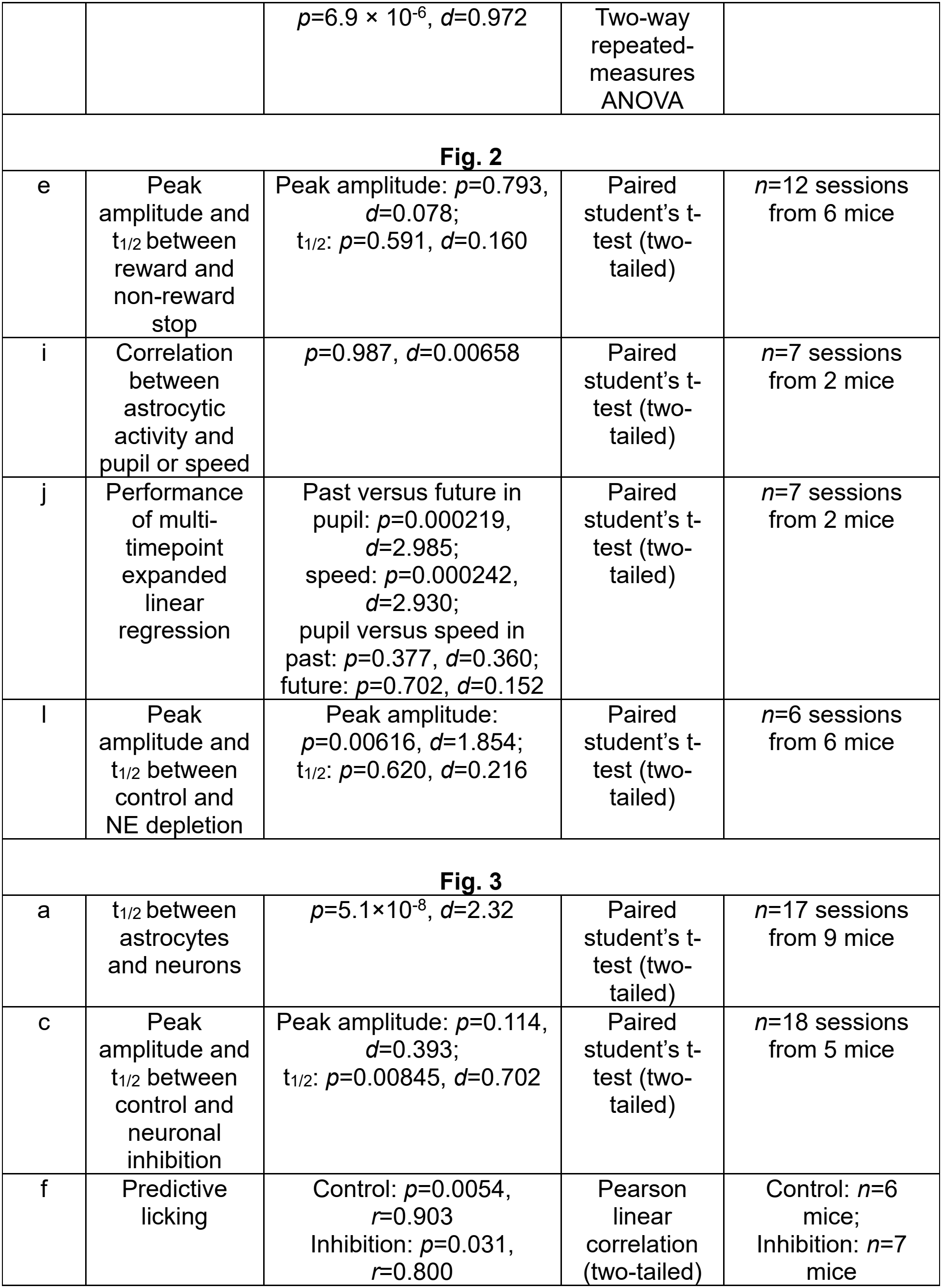
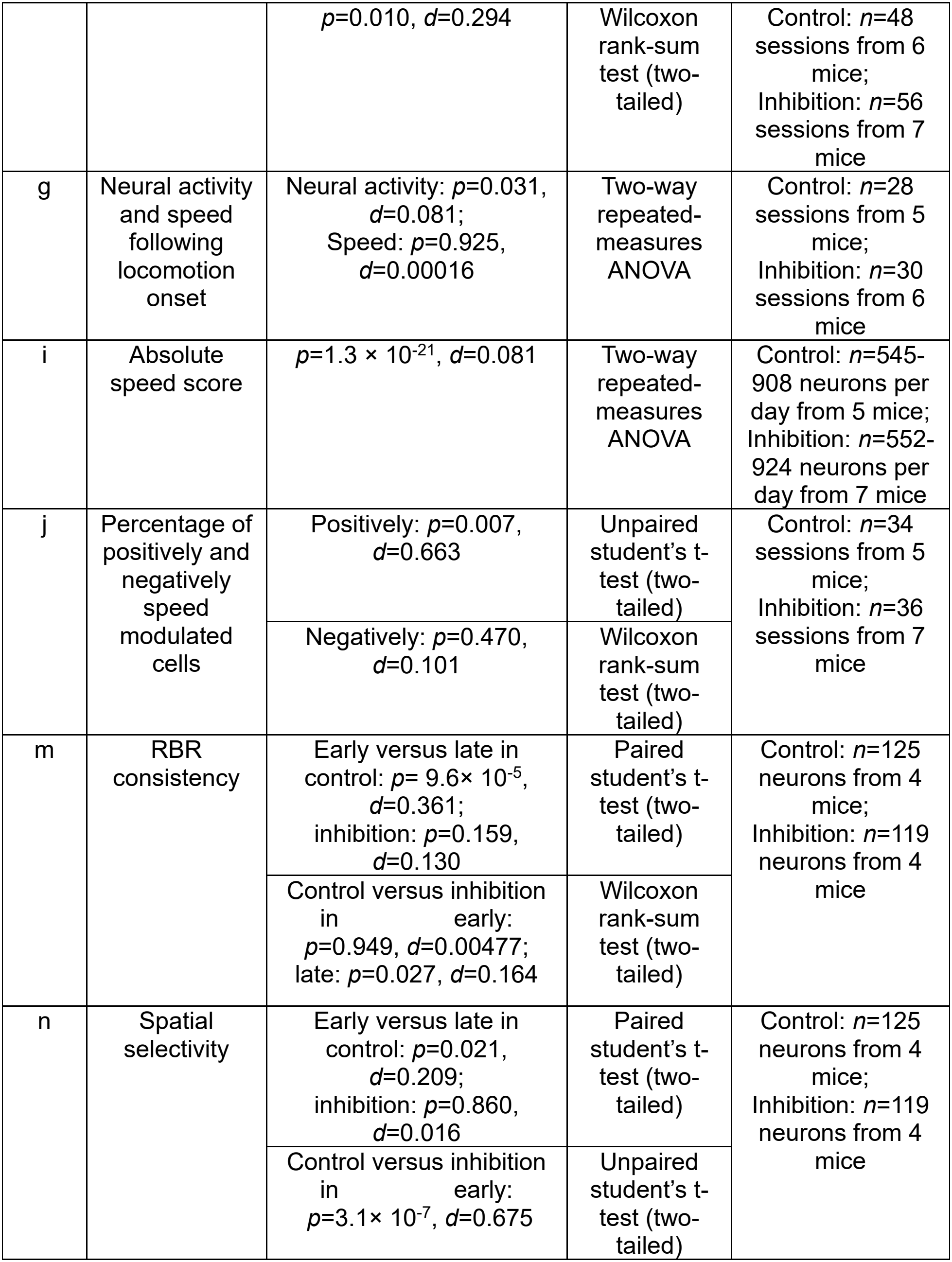
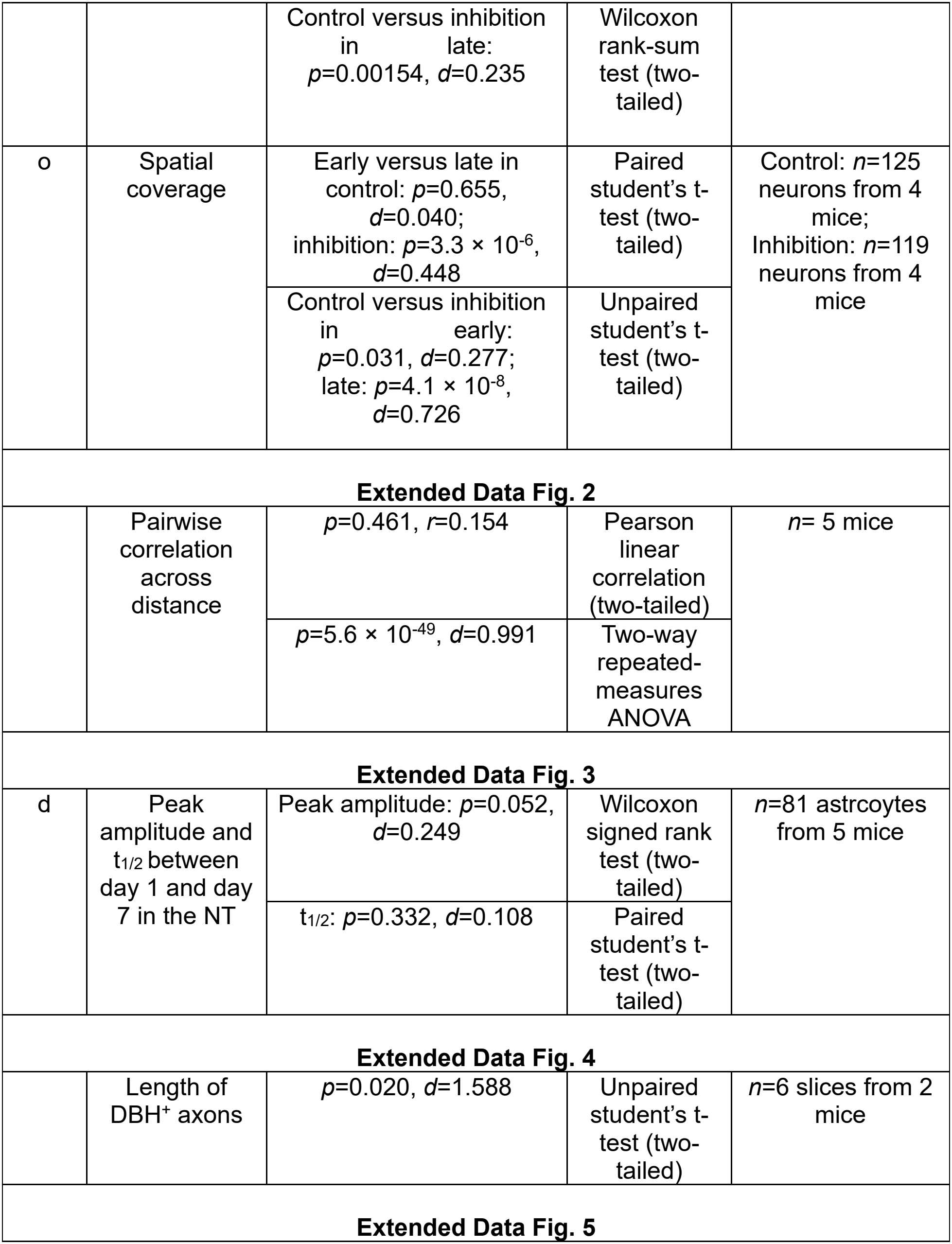
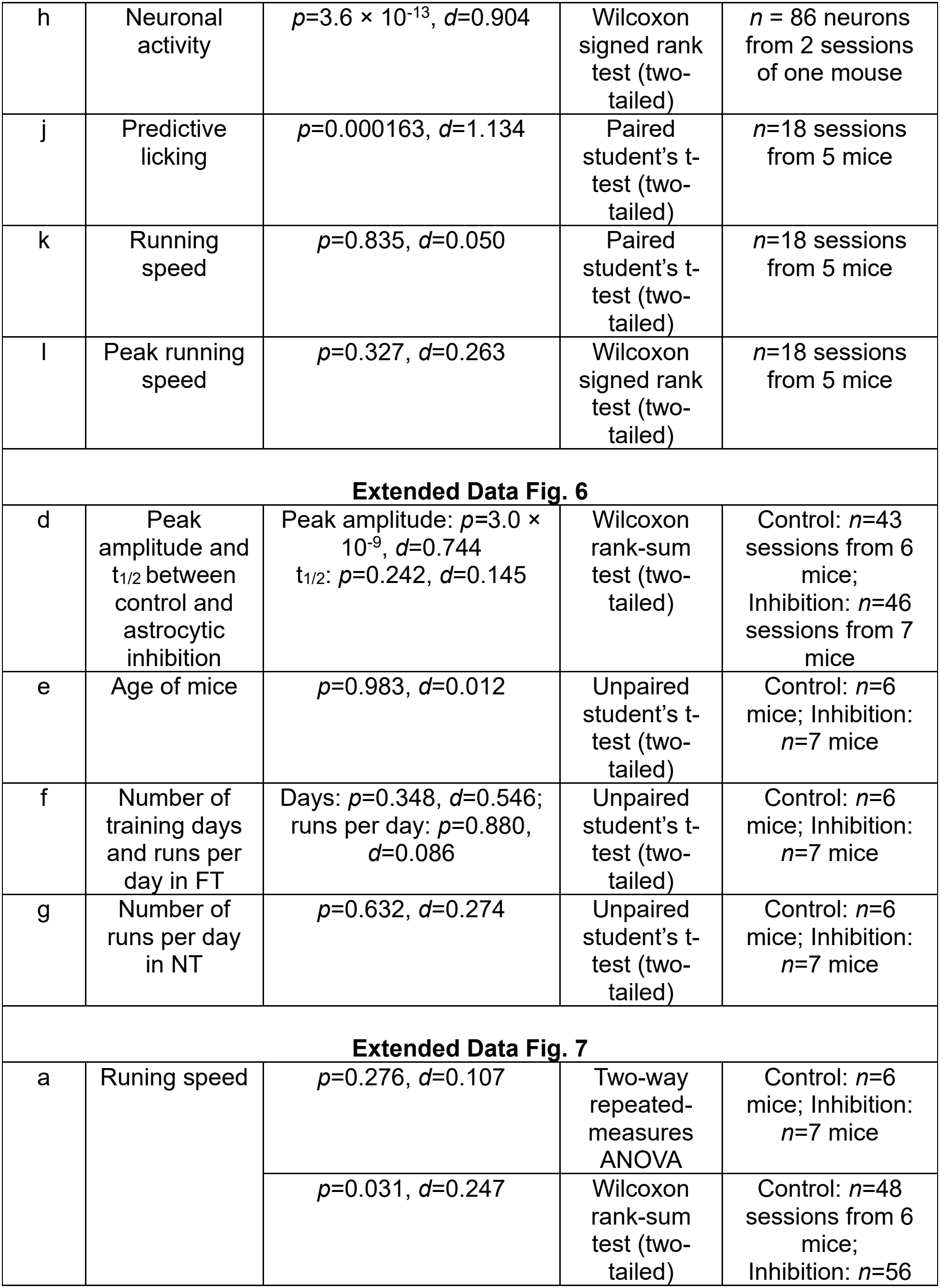
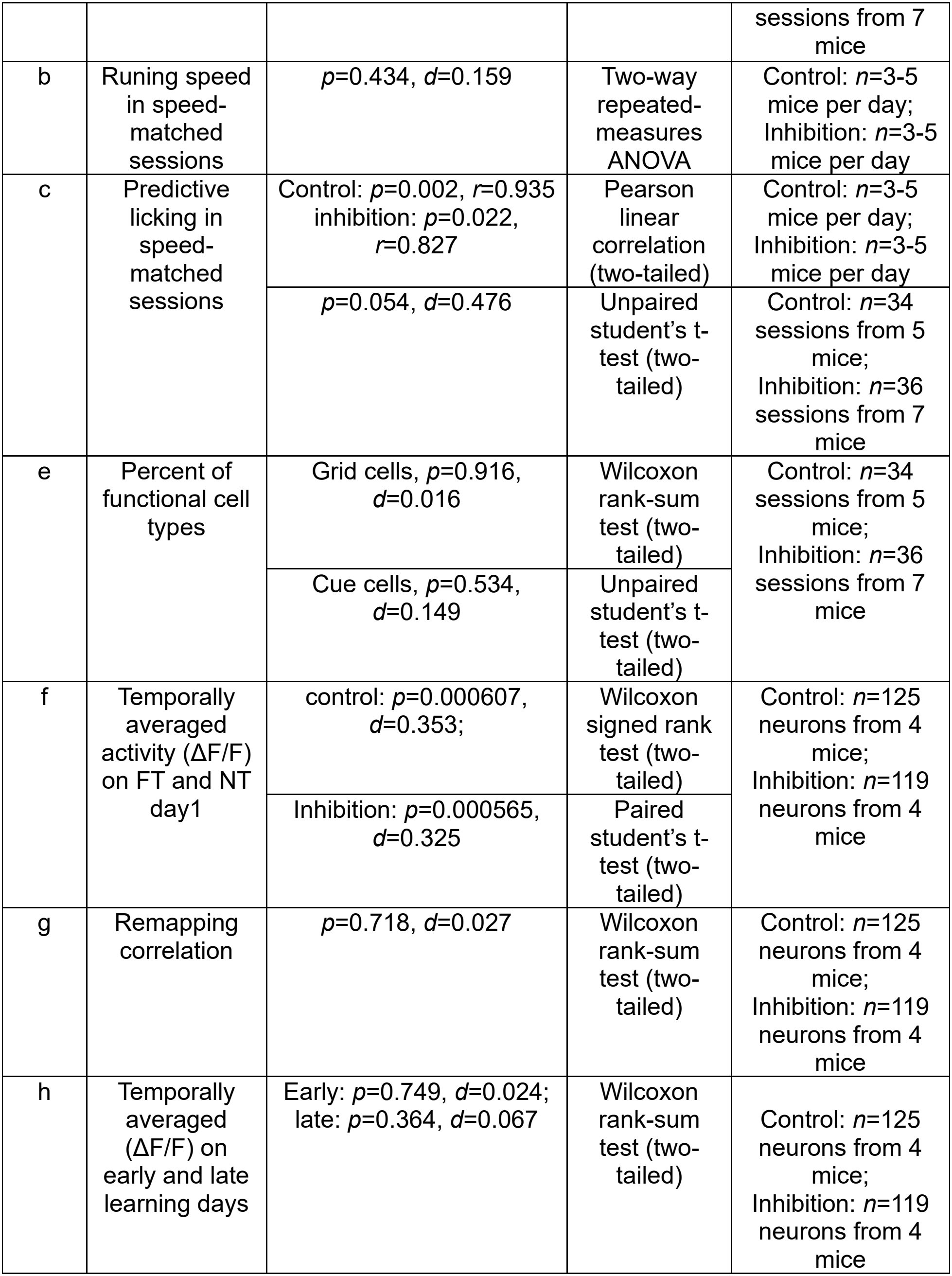

| Panel | Comparison | *p* value, *r* or effect size (*d*) | Statistical Test | Number of samples |
|---|---|---|---|---|
| **Fig. 1** |  |  |  |  |
| f | Predictive licking across days | *p*=0.0259, *r*=0.8143 | Pearson linear correlation (two-tailed) | *n*=5 mice |
| h | Peak amplitude, duration, frequency | Peak amplitude: *p*=0.116, *d*=0.059<br>frequency: *p*=3.9 × 10<sup>-100</sup>, *d*=0.796<br>duration: *p*=3.4 × 10<sup>-46</sup>, *d*=0.534 | Wilcoxon rank-sum test (two-tailed) | astrocytes: *n*=314 cells from 5 mice;<br>neurons: *n*=982 cells from 5 mice |
| i | Pairwise correlation across days | *p*=0, *d*=0.586 | Two-way repeated-measures ANOVA | astrocyte: *n*=5240-13087 cell pairs per day;<br>neuron: *n*=8229-139195 cell pairs per day |
| l | Spearman rank correlation between activity sequences | Real versus shuffled astrocytic sequences: *p*=0.000535, *d*=3.597 | Paired student’s t-test (two-tailed) | *n*=5 mice |
|  |  | Real astrocytic versus real neural sequences: *p*=0.062, *d*=1.000;<br>real versus shuffled neural sequences: *p*=0.659, *d*=0.213 | Wilcoxon signed rank test (two-tailed) |  |
| m | Spearman rank correlation between activity sequences | Real versus shuffled astrocytic sequences: *p*=0.023, *d*=1.610;<br>real astrocytic versus real neural sequences: *p*=0.026, *d*=1.535;<br>real versus shuffled neural sequences: *p*=0.958, *d*=0.021 | Paired student’s t-test (two-tailed) | *n*=5 mice |
| n | Decoding performance | Astrocytes: *p*=0.154, *r*=0.600;<br>Neurons: *p*=0.0074, *r*=0.890 | Pearson linear correlation (two-tailed) | *n*=5 mice |
|  |  | *p*=6.9 × 10<sup>-6</sup>, *d*=0.972 | Two-way repeated-measures ANOVA |  |
| **Fig. 2** |  |  |  |  |
| e | Peak amplitude and t<sub>1/2</sub> between reward and non-reward stop | Peak amplitude: *p*=0.793, *d*=0.078;<br>t<sub>1/2</sub>: *p*=0.591, *d*=0.160 | Paired student’s t-test (two-tailed) | *n*=12 sessions from 6 mice |
| i | Correlation between astrocytic activity and pupil or speed | *p*=0.987, *d*=0.00658 | Paired student’s t-test (two-tailed) | *n*=7 sessions from 2 mice |
| j | Performance of multi-timepoint expanded linear regression | Past versus future in pupil: *p*=0.000219, *d*=2.985;<br>speed: *p*=0.000242, *d*=2.930;<br>pupil versus speed in past: *p*=0.377, *d*=0.360;<br>future: *p*=0.702, *d*=0.152 | Paired student’s t-test (two-tailed) | *n*=7 sessions from 2 mice |
| l | Peak amplitude and t<sub>1/2</sub> between control and NE depletion | Peak amplitude: *p*=0.00616, *d*=1.854;<br>t<sub>1/2</sub>: *p*=0.620, *d*=0.216 | Paired student’s t-test (two-tailed) | *n*=6 sessions from 6 mice |
| **Fig. 3** |  |  |  |  |
| a | t<sub>1/2</sub> between astrocytes and neurons | *p*=5.1×10<sup>-8</sup>, *d*=2.32 | Paired student’s t-test (two-tailed) | *n*=17 sessions from 9 mice |
| c | Peak amplitude and t<sub>1/2</sub> between control and neuronal inhibition | Peak amplitude: *p*=0.114, *d*=0.393;<br>t<sub>1/2</sub>: *p*=0.00845, *d*=0.702 | Paired student’s t-test (two-tailed) | *n*=18 sessions from 5 mice |
| f | Predictive licking | Control: *p*=0.0054, *r*=0.903<br>Inhibition: *p*=0.031, *r*=0.800 | Pearson linear correlation (two-tailed) | Control: *n*=6 mice;<br>Inhibition: *n*=7 mice |
|  |  | *p*=0.010, *d*=0.294 | Wilcoxon rank-sum test (two-tailed) | Control: *n*=48 sessions from 6 mice;<br>Inhibition: *n*=56 sessions from 7 mice |
| g | Neural activity and speed following locomotion onset | Neural activity: *p*=0.031, *d*=0.081;<br>Speed: *p*=0.925, *d*=0.00016 | Two-way repeated-measures ANOVA | Control: *n*=28 sessions from 5 mice;<br>Inhibition: *n*=30 sessions from 6 mice |
| i | Absolute speed score | *p*=1.3 × 10<sup>-21</sup>, *d*=0.081 | Two-way repeated-measures ANOVA | Control: *n*=545-908 neurons per day from 5 mice;<br>Inhibition: *n*=552-924 neurons per day from 7 mice |
| j | Percentage of positively and negatively speed modulated cells | Positively: *p*=0.007, *d*=0.663 | Unpaired student’s t-test (two-tailed) | Control: *n*=34 sessions from 5 mice;<br>Inhibition: *n*=36 sessions from 7 mice |
|  |  | Negatively: *p*=0.470, *d*=0.101 | Wilcoxon rank-sum test (two-tailed) |  |
| m | RBR consistency | Early versus late in control: *p*= 9.6× 10<sup>-5</sup>, *d*=0.361;<br>inhibition: *p*=0.159, *d*=0.130 | Paired student’s t-test (two-tailed) | Control: *n*=125 neurons from 4 mice;<br>Inhibition: *n*=119 neurons from 4 mice |
|  |  | Control versus inhibition in early:<br>*p*=0.949, *d*=0.00477;<br>late: *p*=0.027, *d*=0.164 | Wilcoxon rank-sum test (two-tailed) |  |
| n | Spatial selectivity | Early versus late in control: *p*=0.021, *d*=0.209;<br>inhibition: *p*=0.860, *d*=0.016 | Paired student’s t-test (two-tailed) | Control: *n*=125 neurons from 4 mice;<br>Inhibition: *n*=119 neurons from 4 mice |
|  |  | Control versus inhibition in early:<br>*p*=3.1× 10<sup>-7</sup>, *d*=0.675 | Unpaired student’s t-test (two-tailed) |  |
|  |  | Control versus inhibition in late:<br>*p*=0.00154, *d*=0.235 | Wilcoxon rank-sum test (two-tailed) |  |
| o | Spatial coverage | Early versus late in control: *p*=0.655, *d*=0.040;<br>inhibition: *p*=3.3 × 10<sup>-6</sup>, *d*=0.448 | Paired student’s t-test (two-tailed) | Control: *n*=125 neurons from 4 mice;<br>Inhibition: *n*=119 neurons from 4 mice |
|  |  | Control versus inhibition in early:<br>*p*=0.031, *d*=0.277;<br>late: *p*=4.1 × 10<sup>-8</sup>, *d*=0.726 | Unpaired student’s t-test (two-tailed) |  |
| **Extended Data Fig. 2** |  |  |  |  |
|  | Pairwise correlation across distance | *p*=0.461, *r*=0.154 | Pearson linear correlation (two-tailed) | *n*= 5 mice |
|  |  | *p*=5.6 × 10<sup>-49</sup>, *d*=0.991 | Two-way repeated-measures ANOVA |  |
| **Extended Data Fig. 3** |  |  |  |  |
| d | Peak amplitude and t<sub>1/2</sub> between day 1 and day 7 in the NT | Peak amplitude: *p*=0.052, *d*=0.249 | Wilcoxon signed rank test (two-tailed) | *n*=81 astrcoytes from 5 mice |
|  |  | t<sub>1/2</sub>: *p*=0.332, *d*=0.108 | Paired student’s t-test (two-tailed) |  |
| **Extended Data Fig. 4** |  |  |  |  |
|  | Length of DBH<sup>+</sup> axons | *p*=0.020, *d*=1.588 | Unpaired student’s t-test (two-tailed) | *n*=6 slices from 2 mice |
| **Extended Data Fig. 5** |  |  |  |  |
| h | Neuronal activity | *p*=3.6 × 10<sup>-13</sup>, *d*=0.904 | Wilcoxon signed rank test (two-tailed) | *n* = 86 neurons from 2 sessions of one mouse |
| j | Predictive licking | *p*=0.000163, *d*=1.134 | Paired student’s t-test (two-tailed) | *n*=18 sessions from 5 mice |
| k | Running speed | *p*=0.835, *d*=0.050 | Paired student’s t-test (two-tailed) | *n*=18 sessions from 5 mice |
| l | Peak running speed | *p*=0.327, *d*=0.263 | Wilcoxon signed rank test (two-tailed) | *n*=18 sessions from 5 mice |
| **Extended Data Fig. 6** |  |  |  |  |
| d | Peak amplitude and t<sub>1/2</sub> between control and astrocytic inhibition | Peak amplitude: *p*=3.0 × 10<sup>-9</sup>, *d*=0.744<br>t<sub>1/2</sub>: *p*=0.242, *d*=0.145 | Wilcoxon rank-sum test (two-tailed) | Control: *n*=43 sessions from 6 mice;<br>Inhibition: *n*=46 sessions from 7 mice |
| e | Age of mice | *p*=0.983, *d*=0.012 | Unpaired student’s t-test (two-tailed) | Control: *n*=6 mice; Inhibition: *n*=7 mice |
| f | Number of training days and runs per day in FT | Days: *p*=0.348, *d*=0.546;<br>runs per day: *p*=0.880, *d*=0.086 | Unpaired student’s t-test (two-tailed) | Control: *n*=6 mice; Inhibition: *n*=7 mice |
| g | Number of runs per day in NT | *p*=0.632, *d*=0.274 | Unpaired student’s t-test (two-tailed) | Control: *n*=6 mice; Inhibition: *n*=7 mice |
| **Extended Data Fig. 7** |  |  |  |  |
| a | Runing speed | *p*=0.276, *d*=0.107 | Two-way repeated-measures ANOVA | Control: *n*=6 mice; Inhibition: *n*=7 mice |
|  |  | *p*=0.031, *d*=0.247 | Wilcoxon rank-sum test (two-tailed) | Control: *n*=48 sessions from 6 mice;<br>Inhibition: *n*=56 |
|  |  |  |  | sessions from 7 mice |
| b | Runing speed in speed-matched sessions | *p*=0.434, *d*=0.159 | Two-way repeated-measures ANOVA | Control: *n*=3-5 mice per day;<br>Inhibition: *n*=3-5 mice per day |
| c | Predictive licking in speed-matched sessions | Control: *p*=0.002, *r*=0.935<br>inhibition: *p*=0.022, *r*=0.827 | Pearson linear correlation (two-tailed) | Control: *n*=3-5 mice per day;<br>Inhibition: *n*=3-5 mice per day |
|  |  | *p*=0.054, *d*=0.476 | Unpaired student’s t-test (two-tailed) | Control: *n*=34 sessions from 5 mice;<br>Inhibition: *n*=36 sessions from 7 mice |
| e | Percent of functional cell types | Grid cells, *p*=0.916, *d*=0.016 | Wilcoxon rank-sum test (two-tailed) | Control: *n*=34 sessions from 5 mice;<br>Inhibition: *n*=36 sessions from 7 mice |
|  |  | Cue cells, *p*=0.534, *d*=0.149 | Unpaired student’s t-test (two-tailed) |  |
| f | Temporally averaged activity (ΔF/F) on FT and NT day1 | control: *p*=0.000607, *d*=0.353; | Wilcoxon signed rank test (two-tailed) | Control: *n*=125 neurons from 4 mice;<br>Inhibition: *n*=119 neurons from 4 mice |
|  |  | Inhibition: *p*=0.000565, *d*=0.325 | Paired student’s t-test (two-tailed) |  |
| g | Remapping correlation | *p*=0.718, *d*=0.027 | Wilcoxon rank-sum test (two-tailed) | Control: *n*=125 neurons from 4 mice;<br>Inhibition: *n*=119 neurons from 4 mice |
| h | Temporally averaged (ΔF/F) on early and late learning days | Early: *p*=0.749, *d*=0.024;<br>late: *p*=0.364, *d*=0.067 | Wilcoxon rank-sum test (two-tailed) | Control: *n*=125 neurons from 4 mice;<br>Inhibition: *n*=119 neurons from 4 mice |

